# Whole-brain spatiotemporal mapping of microglia-associated neuroinflammation

**DOI:** 10.64898/2026.12.08.772157

**Authors:** Lea Lydolph Larsen, Katrine Skovgård, Kasper Winther Andersen, Johanna Perens, Thomas Topilko, Lejla Vahl Becirovic, Tim Wellinghof, Brianna Carney, Roberta Brambilla, Jacob Hecksher Sørensen, Urmas Roostalu, Kate Lykke Lambertsen

**Author notes:** Corresponding authors: Lea Lydolph Larsen and Kate Lykke Lambertsen. Now at Vibraint ApS (Johanna Perens, Thomas Topilko, Jacob Hecksher Sørensen).

## Abstract

**Background:** Microglia are crucial for the neuroinflammatory response in neurological disorders. They exhibit characteristic changes in gene expression and morphology in response to diverse stimuli that are also influenced by their spatial context. In ischemic stroke microglia rapidly respond to the focal injury, but little is known about how these responses extend across the brain and evolve over time at sites of secondary injuries.

**Methods:** We present a 3D imaging toolbox integrating whole-brain mRNA and protein staining, tissue clearing, and light-sheet fluorescence microscopy, supported by a custom AI-driven analysis pipeline for mapping microglial markers across more than 800 brain regions. We applied this toolbox to the permanent middle cerebral artery occlusion model of stroke, assessing post-ischemic responses at 1, 7 and 14 days. Transgelin (SM22a) staining mapped the arterial network and verified the occlusion site.

**Results:** Around the infarct, microglial volume fraction, measured by ionized calcium-binding adaptor molecule 1 (IBA1) immunostaining, and *Hexb* and *Trem2* mRNA expression showed a distance-dependent gradient, with the strongest responses adjacent to the infarct core at 7 days. Brain-wide, IBA1 changes involved cortex, thalamus and fiber tracts at 1 and 7 days and largely resolved by 14 days, although increased IBA1 intensity persisted in a subset of regions. In contrast, *Hexb* expression was unchanged at day 1, increased by 7 days and remained elevated at 14 days in the sensorimotor cortex, descending fiber tracts and somatosensory thalamic nuclei. *Trem2* was confined to a subset of these regions; it peaked at 7 days in callosal fiber tracts, whereas the highest levels in the ventral posterior thalamus were reached at 14 days. The utility of *Hexb* and *Trem2* as markers was further supported in a proof-of-principle study in the experimental autoimmune encephalomyelitis model, where both transcripts showed increased signal across widespread brain regions, including the cerebellum, medulla and hypothalamus.

**Conclusions:** This study establishes a pipeline for quantitative whole-brain imaging of microglia, facilitating simultaneous assessment of spatial distribution and expression profiles defined by microglia-associated markers. In ischemic stroke, this approach reveals that microglia-associated responses extend beyond the infarct to thalamic nuclei and fiber tracts, with region-specific temporal dynamics.

## Background

Neuroinflammation is a hallmark of both acute and chronic neurological disorders and is a major determinant of disease progression, tissue repair, and neurological recovery (reviewed in [1, 2]). As the resident macrophages of the central nervous system (CNS), microglia are the principal coordinators of this response. Under physiological conditions, they maintain tissue homeostasis through continuous immune surveillance, synaptic remodelling, and clearance of cellular debris. Following injury, however, microglia rapidly undergo profound morphological, metabolic, and transcriptional changes, adopting diverse functional states that orchestrate neuroinflammatory signalling, phagocytosis, vascular remodelling, and tissue repair [3–5]. Recent single-cell and spatial transcriptomic studies have fundamentally changed our understanding of microglial biology by demonstrating that these responses are highly heterogeneous and strongly influenced by both anatomical location and disease stage ([3, 4, 6] and reviewed in [5, 7]). Consequently, neuroinflammation should no longer be viewed as a uniform process but rather as a dynamic, spatially organized response to brain injury that evolves throughout the CNS.

Ischemic stroke triggers one of the most extensive neuroinflammatory responses. Within hours after arterial occlusion, microglia accumulate in the infarct core and surrounding peri-infarct area, where they remove necrotic debris, secrete inflammatory mediators, regulate blood-brain barrier (BBB) integrity, and contribute to tissue remodelling (reviewed in [8, 9]). However, stroke pathology extends far beyond the primary ischemic lesion. Loss of structural and functional connectivity initiates progressive secondary anterograde and retrograde degeneration in anatomically connected brain regions, particularly within the ipsilateral thalamus and descending white matter pathways ([10, 11] and reviewed in [12, 13]). These remote changes are accompanied by persistent neuroinflammation that develops over days to weeks after the initial insult and is increasingly recognized as a major contributor to chronic neurological impairment (reviewed in [14]). Although secondary neurodegeneration has been extensively described, it remains unclear how microglial responses evolve across the entire brain after ischemic stroke and whether distinct activation patterns emerge in different anatomical compartments over time.

Addressing this requires experimental approaches capable of preserving the three-dimensional organization of the brain. Conventional histological analyses provide excellent cellular resolution but are restricted to individual tissue sections and selected regions of interest, thereby limiting comprehensive assessment of distributed neuroinflammatory responses. Advances in tissue clearing and light-sheet fluorescence microscopy (LSFM) now enable imaging of the intact brain at cellular resolution, while spatial transcriptomics resolves gene expression within its anatomical context [15–19]. Nevertheless, few studies have combined these technologies into quantitative whole-brain workflows that integrate protein expression, gene expression, and anatomical information to investigate neuroinflammation. As a result, the relationship between local peri-infarct neuroinflammation and delayed secondary neuroinflammatory responses throughout anatomically connected brain regions remains poorly understood.

Reliable whole-brain characterization of microglia further depends on molecular markers. Ionized calcium-binding adaptor molecule 1 (IBA1) remains the most widely used marker for assessing microglial abundance and morphological changes following CNS injury [20]. However, protein localization alone provides limited insights into the underlying transcriptional programs. Recent transcriptomic studies have identified *Hexb*, encoding the lysosomal enzyme β-hexosaminidase subunit β, as one of the most robust microglia-enriched genes across physiological and pathological conditions [21–24]. Unlike canonical homeostatic markers such as the G-protein-coupled receptor *P2ry12* and transmembrane protein 119 (*Tmem119*), whose expression is frequently lost during activation [21, 25, 26], *Hexb* expression is largely maintained across diverse microglial states, making it a stable marker for identifying the overall microglial population independently of activation status [21]. In contrast, triggering receptor expressed on myeloid cells 2 (*Trem2*) is induced during neurodegeneration and tissue injury, where it regulates lipid metabolism, lysosomal function, phagocytosis, and survival of injury-responsive microglia ([26–28] and reviewed in [29]). TREM2-dependent signalling has emerged as a central regulator of disease-associated microglial phenotypes across multiple neurological disorders [25, 26, 30] and is increasingly implicated in the response to ischemic stroke [27, 29, 31]. Together, IBA1, *Hexb*, and *Trem2* provide complementary readouts of microglial abundance, spatial distribution, and injury-associated transcriptional activation.

In the present study, we established an integrated whole-brain imaging and analysis pipeline to investigate the spatiotemporal organization of microglia-associated neuroinflammation following experimental stroke. Using the permanent middle cerebral artery occlusion (pMCAO) model in mice, we mapped IBA1 protein together with the microglia-enriched transcript *Hexb* and the injury-associated transcript *Trem2* across the brain at 1, 7 and 14 days after stroke, and visualized the cerebral vasculature using smooth muscle protein 22a (SM22a), allowing for identification of the arterial ligation site. This approach revealed a distance-dependent peri-infarct response as well as secondary microglia-associated responses in thalamic nuclei and fiber tracts with region-specific temporal dynamics. Finally, we demonstrate the broader applicability of this approach in experimental autoimmune encephalomyelitis (EAE), illustrating its potential for quantitative whole-brain studies of neuroinflammation.

## Materials and methods

### Animals

All *in vivo* experiments related to the pMCAO studies were conducted at the University of Southern Denmark and performed in accordance with guidelines and permits issued by the Danish Animal Experiments Inspectorate (protocol number 2023-15-0201-01603). Male C57BL/6J mice (17 weeks old upon arrival; Janvier Labs, France; n = 60) were used. Mice were group-housed (maximum 6 mice/cage) in a temperature- and humidity-controlled environment with a 12:12 h light-dark cycle and provided *ad libitum* access to chow and water. Mice were acclimatized for one week, resulting in an age of 18 weeks at study start. *In vivo* experiments related to the EAE study were conducted at the University of Miami Miller School of Medicine, Florida, USA and performed in accordance with protocols and guidelines approved by the Institutional Animal Care and Use Committee (IACUC) of the University of Miami (protocol number 23-074). Female C57BL/6J mice (aged 9-10 weeks; The Jackson Laboratory, USA; n = 4) were used. Mice were group-housed (maximum 5 mice/cage) in the Animal Core Facility of The Miami Project to Cure Paralysis in a virus- and antigen-free, temperature- and humidity-controlled room with a 12:12 h light-dark cycle and provided *ad libitum* access to chow and water. Mice were assigned randomly to cages upon arrival. No animals died during surgery and post-op. Analysis exclusion criteria is listed in the related paragraph. Blinding during analysis is not applicable, as we use an automated analysis pipeline across all groups. Samples were scanned in random order.

### Permanent middle cerebral artery occlusion model

The pMCAO procedure was used to induce experimental stroke in mice (n = 36) by occluding the left distal middle cerebral artery (MCA) as previously described [32, 33]. Briefly, surgery was performed under general anaesthesia, using a 1:2:1 solution of Hypnorm (fentanyl citrate (0.315 mg/ml, VetaPharma) and fluanisone (10 mg/ml VetaPharma)), sterile water, and Midazolam (5 mg/mL, Dormicum). The anaesthetic dose was administered subcutaneously (s.c., in the neck) at 0.16 mL/10 g of body weight. An incision was made in the skin and underlying muscles between the left eye and ear, followed by a craniotomy to expose the left MCA. The distal MCA was then occluded by electrocoagulation using bipolar micro-forceps. Following pMCAO, the skin was sutured, and postoperative care included subcutaneous injection of physiological 0.9% saline (0.1 mL, s.c.) to prevent dehydration, and Viscotears ointment (2 mg/g, Bausch & Lomb) for corneal protection. Postoperative analgesia was administered s.c. three times at 8-hour intervals, beginning at the time of surgery. Mice received 100 µL buprenorphine (0.003 mg per dose; Temgesic, 0.3 mg/mL), prepared by diluting 1:10 in 0.9% saline. Following surgery, animals were housed in a 28 °C recovery room for 24 hours before being returned to the standard animal facility.

### Experimental autoimmune encephalomyelitis model

Active EAE was induced in 10-week-old female mice (n=2) by immunization with myelin oligodendrocyte glycoprotein 35–55 (MOG_35-55_) peptide (BioSynthesis Inc.), as previously described [34–36]. Briefly, mice received two intraperitoneal (i.p.) injections of pertussis toxin (PTX) (List Biological Laboratory, #181) dissolved in phosphate-buffered saline (PBS) (400 ng/mouse; day 0 and day 2), and one s.c. injection of MOG_35-55_ peptide (330 ng/mouse; day 1) emulsified in complete Freund’s adjuvant, which was prepared fresh by combining incomplete Freund’s adjuvant (BD Pharmingen, #263910) with inactivated M*ycobacterium tuberculosis* H37Ra (BD Pharmingen, #231141) (1 mg/ml). Age-matched naïve female mice (n = 2) served as controls.

### Termination and tissue sampling

Following pMCAO, mice were sacrificed at three post-stroke timepoints: day 1 (n = 12), day 7 (n = 12), and day 14 (n = 12). Age-matched non-operated control animals were included at day 1 and day 14 (n = 12 per timepoint). Mice were euthanized by i.p. injection of an 8:1:1 mixture of saline, pentobarbital (400 mg/mL), and lidocaine (10 mg/mL), followed by transcardial perfusion with 5 mL heparinized PBS (15,000 IU/L) and fixative. At each timepoint, half of the animals were perfusion-fixed with ice-cold 4% paraformaldehyde (PFA) for downstream *in situ* hybridization (ISH), and the other half with 10% neutral buffered formalin (NBF) at room temperature (RT) for immunohistochemistry (IHC). Brains were dissected and post-fixed overnight in the same fixative used for perfusion. EAE mice (n = 2) were sacrificed at 18 days post induction. Age-matched naïve controls (n = 2) were sacrificed at the same time. Mice were euthanized by i.p. injection of tribromoethanol (avertin; 400 mg/kg), followed by transcardial perfusion with 0.1 M PBS followed by 4% PFA in 0.1 M PBS. Brains were dissected and post-fixed overnight in 4% PFA at 4°C. All PFA-fixed tissues were dehydrated through a graded methanol (MeOH) series in water of 60%, 80%, 2 × 100%, each step for 1 h at RT with agitation and stored in 100% MeOH at 4°C. NBF-fixed tissues were transferred to PBS with 0.02% sodium azide and stored at 4 °C until further processing.

### Whole-brain in situ hybridization and tissue clearing

For whole-brain ISH, we established an optimized protocol for mouse brain neuroinflammation imaging based on hybridization chain reaction (HCR) technology, incorporating the general buffer composition and proteinase steps from the mFISH3D protocol [16] and the principles of fluorescent signal preservation after ISH in organic solvents from the TRISCO protocol [17].

Brain samples designated for ISH were equilibrated to RT and incubated for 2 h in a solution of 66% dichloromethane (DCM) and 33% MeOH. The solution was then replaced with fresh DCM/MeOH, and samples were incubated overnight at RT. DCM was incorporated into the protocol for delipidation to enhance sample transparency and probe penetration. All incubation steps in the protocol were carried out with continuous agitation on a horizontal shaker. Samples were washed twice for 1 h each in 100% MeOH at RT and then bleached in 5% hydrogen peroxide (H_2_O_2_) in MeOH overnight at 4°C. Samples were then rehydrated through a graded MeOH series in water of 100%, 80%, 50%, 30%, each step for 1 h, with the last step carried out overnight at RT. Samples were washed in Wash buffer 1 (0.01% Tween-20, 20 mM citric acid, 5x saline-sodium citrate (SSC)) for 1 h at RT, after which the buffer was renewed, and the samples were incubated for 1 h at 4°C. Meanwhile, Wash buffer 2 (0.01% Tween-20, 4 mM citric acid, 2xSSC) containing 10 µg/mL proteinase K was cooled down to 4°C, added to the samples, and incubated for 3.5 h at RT. A gradual increase in proteinase K activity was implemented to maintain sample integrity while improving the penetration of the HCR probes. Samples were then washed twice for 1 h in Wash buffer 1, followed by post-fixation in 4% PFA for 2 h at RT. Samples were then washed in Wash buffer 1 for 1 h, 10 min, 30 min, overnight, and then twice for 1 h each on the following day, all at RT. Samples were pre-hybridized overnight at 37 °C in hybridization buffer (30% formamide, 0.01% Tween-20, 9 mM citric acid, 3% PEG8000, 5× SSC). Hereafter, samples were incubated in fresh hybridization buffer for 1 h at 37 °C, after which the buffer was replaced with hybridization buffer containing 4 nM of each probe (*Hexb, Trem2* probe pairs for the pMCAO study, *Hexb, Trem2, Mbp* probe pairs for the EAE study; Molecular Instruments, Los Angeles, CA, USA) and incubated for 3 days at 37°C. Samples were washed in Wash Buffer 1 containing 10% formamide for 1 h and 2 h at 37 °C, followed by two washes in Wash Buffer 1 for 2 h each at 37 °C, and finally in hybridization buffer overnight at RT. Amplification was performed the following day, beginning with a 2 h incubation in hybridization buffer at RT. Meanwhile, hairpins were thawed, snap-cooled by heating to 95 °C for 90 s, and then left in the dark for 30 min at RT. Snap-cooled hairpins, 60 nM of each (AF647 for *Hexb* and Cy7.5 for *Trem2* in the pMCAO study and AF546 for *Mbp*, AF647 for *Hexb*, and Cy7.5 for *Trem2* in the EAE study; Molecular Instruments), were added to fresh hybridization buffer, and samples were incubated for 2 days at RT. Samples were washed 3 times in Wash buffer 1 for 1 h each at RT, and then overnight at RT. The following day, samples were washed again in Wash buffer 1 at RT for 3 h, 4 h, and then overnight. Samples were then washed four times in Tris-HCl (pH 7.5), 1 h each, with the last step overnight at RT. Finally, samples were incubated for 3.5 h in a solution of 66% DCM and 33% MeOH at RT, followed by two 15 min washes in 100% DCM at RT. Samples were then transferred to ethyl cinnamate (ECi; Sigma-Aldrich) for optical clearing.

### Whole-brain immunostaining and tissue clearing

Brain samples designated for immunostaining were processed using a modified version of the previously described protocol for immunolabelling-enabled 3D imaging of solvent-cleared organs (iDISCO) [15]. All incubation steps in the protocol were carried out with continuous agitation. Samples were equilibrated to RT and dehydrated through a graded MeOH series in water of 20%, 40%, 60%, 80% and two times 100% MeOH, each step for 1 h at RT. Finally, they were incubated in 66% DCM and 33% MeOH overnight at RT. The following day, samples were washed twice for 30 min in 100% MeOH at RT, chilled to 4°C, and then bleached overnight at 4°C in 5% H_2_O_2_ in MeOH. Samples were then rehydrated through a graded MeOH/PTx.2 (PBS with 0.2% Triton X-100) series of 80%, 60%, 40%, 20% MeOH, followed by two washes in PTx.2, each step for 1 h at RT. Samples were then transferred to permeabilization solution (PBS with 0.2% Triton X-100, 20% dimethyl sulfoxide (DMSO), 0.3 M glycine, 0.02% NaN_3_) and incubated for 3 days at 37°C. Blocking was carried out in blocking solution (PBS with 0.2% Triton X-100, 10% DMSO, 6% donkey serum (DS), and 0.02% NaN₃) for 2 days at 37°C. The samples were incubated with fluorophore-conjugated primary antibodies in PTwH (PBS with 0.1% Tween-20 and 2.5 IU/mL heparin) with 5% DMSO and 3% DS for 20 days at 37°C. Primary antibodies included anti-IBA1 (1:60, 019-19741, FUJIFILM Wako, Osaka, Japan) conjugated to AF647 (A20186, Invitrogen, Waltham, MA, USA) and anti-SM22a (1:250, ab14106, Abcam, Cambridge, UK) conjugated to AF790 (A20189, Invitrogen, Waltham, MA, USA). Conjugations were carried out according to the manufacturer’s instructions. Samples were then washed in PTwH at RT for 10 min, 20 min, 30 min, 1 h, 2 h, and finally overnight. The following day, PTwH was replaced, and samples were washed overnight. Hereafter, samples were dehydrated through a graded MeOH series in water of 20%, 40%, 60%, 80% and two times 100% MeOH, each step for 1 h at RT and then incubated in 100% MeOH overnight at RT. Finally, samples were incubated for 3.5 h in a solution of 66% DCM and 33% MeOH at RT, followed by two 15 min washes in 100% DCM at RT. Samples were then transferred to ECi for optical clearing.

### Light-sheet imaging

Cleared brains were mounted in an ECi-filled quartz cuvette (length: 2.5 cm, width: 2.5 cm, height: 2.7 cm) and imaged by LSFM (LCS SPIM, Bruker Scientific LLC, Billerica, MA, USA). Brains processed for ISH were imaged at three excitation wavelengths: 561 nm to capture tissue autofluorescence, 642 nm for *Hexb*, and 785 nm for *Trem2*. Brains processed with iDISCO were imaged at three excitation wavelengths: 488 nm for tissue autofluorescence, 642 nm for IBA1, and 785 nm for SM22a. Brains were imaged in an axial orientation using single-sided illumination to capture the right and left hemispheres separately prior to raw data stitching. Images were acquired using 4.4x magnification and a step size of 10 µm, resulting in a final voxel resolution of 5×5x10 µm. Images and videos of whole-brain data were generated using the image viewer software packages Imaris (v10.2.0, Oxford Instruments) and Aivia (v12.0.0, Leica Microsystems). For each sample, the SM22a signal was assessed quantitatively to verify the occlusion of the MCA.

### IBA1 segmentation model development

A 3D residual U-Net model was trained and used for segmentation of the IBA1^+^ signal in the whole-brain light-sheet images at 5×5x10 µm resolution. Patches for model training and evaluation were identified by first splitting the whole dataset up into 672 x 672 x 48 voxel patches. Sampling was performed using a pre-trained image encoder and k-means clustering to ensure that the training data covered the whole input space. The extracted patches were encoded with the Pathology Language-Image Pretraining (PLIP) image encoder [37]. CleanVision [38] was used to remove patches with low information [0.1, 1], blurriness [0.2, 1], or darkness [0.15, 1]. The feature vectors were then projected to 2D using Uniform Manifold Approximation and Projection (UMAP) [39]. Hereafter, k-means clustering (k = 13) was used to cluster the image patches. The patch closest to each cluster centre was extracted and used in the training set, ensuring that the training patches covered the input space. In addition to these 13 image patches, 5 additional patches were manually selected and added to the training set. In each patch, cells were semi-automatically annotated into 3 classes (0 = background, 1 = tissue, 2 = IBA1^+^) using the Random Forest classifier in the Labkit plugin in Fiji [40].

A 3D U-Net with residual connections was trained. The network had a depth of 4 encoder-decoder levels, an initial feature-map size of 16 and an input shape (x, y, z) of (96, 96, 32). The dataset was randomly split into a training set (80%) and a validation set (20%). During model training, the image data were passed to the model as small patches of size (96, 96, 32) and voxel values were converted from uint16 to float32 precision using a square-root transformation followed by normalization (division by 255). Data augmentation was applied during training using the Volumentations library [41] and included flipping (p=0.5), brightness and contrast adjustments (±0.3, p=1.0), and Gaussian blurring (kernel sizes between 3 and 7, p=0.5). Only the training data were augmented; validation data were left unchanged. The model was optimized using the Adam optimizer with a combined Dice and Focal loss function. Model performance was evaluated using the Intersection-over-Union (IoU) metric. The model was optimized over 300 epochs with early stopping (patience = 30, restoring the best epoch). In addition, the learning rate (initially set to 0.0005) was reduced using a reduce-on-plateau scheme (factor=0.5, patience=8, min-delta=0.0001). The final segmentation images were obtained using argmax across the class dimension. During model training, the model was trained for 74 epochs where the early-stopping criterium was met and epoch 44 was recovered as reaching the best validation loss (epoch 44: validation-loss = 0.154, training-loss = 0.177, validation IOU = 0.80, and training IOU = 0.78).

### Hexb segmentation model development

The *Hexb* segmentation model was developed using the same procedure as the IBA1 segmentation model, except that the training dataset consisted of 9 image patches extracted using k-means sampling and 8 manually selected patches. During model training, the model was trained for 163 epochs where the early-stopping criteria were met and epoch 133 recovered as reaching the best validation loss (epoch = 133: validation-loss = 0.235, training-loss = 0.247, validation IOU = 0.80, and training = 0.79). No separate segmentation model was trained for *Trem2*; *Trem2* intensity was quantified within the *Hexb^+^* segmentation (see below).

### Atlas registration (IHC + ISH)

Prior to registration, the imaging channels were aligned to correct for chromatic aberration, and the autofluorescence image volumes were downsampled to 25 μm isotropic resolution.

For IHC, atlas registration was performed by aligning the iDISCO LSFM template of the mouse brain atlas [42, 43] to each individual sample’s autofluorescence 3D volume. Alignment was achieved using multi-resolution affine and B-spline registration with Mattes mutual information as similarity metric using the Elastix image registration toolbox through ITK [44]. The atlas includes major brain divisions, parent regions and sub-regions of different hierarchical levels of the Allen Brain Atlas CCFv3 [45].

The ISH protocol caused non-uniform shrinkage of the brain samples. This shrinkage was most pronounced closer to the brain surface and was therefore mostly pronounced in the outer cortical layers and cerebellum. This shrinkage resulted in poor registration with the iDISCO atlas template. Therefore, registration of the ISH brain samples was performed with a two-stage procedure. First step was to create an ISH template. This was done using all 12 control samples from the study and augmenting with their left-right mirrored versions, resulting in 24 brain samples. A group template was constructed using ANTsPy’s build_template function [46] (v0.6.1) using 10 iterations and using the iDISCO’s atlas as initial template. This method produces a template of the ISH brains where cortex and cerebellum are slightly shrunk in comparison with the iDISCO template. Then the iDISCO template was registered to the ISH template using ANTsPy’s registration using ElasticSyN and the anatomical annotations were transformed using the same parameters. Finally, this ISH template was used to register to each ISH sample using ANTsPy registration. The final atlas registration was manually reviewed for correctness. In addition to aligning the atlases to each individual sample, the sample volumes were also registered to atlas-space for creating group averages for visualizations.

### Infarct segmentation

Infarct cores were manually segmented for both ISH and IHC datasets at 1, 7, and 14 days post-infarction (dpi) using 3D Slicer (v5.8.1). Brain volumes were loaded and segmented in down-sampled space (25µm isotropic resolution). Segmentation was guided by the tissue autofluorescence channel in combination with the *Hexb* (ISH) or IBA1 (IHC) signal. Infarct cores were identified as regions of altered tissue signal relative to the surrounding parenchyma, and an intensity-based masking constraint was applied using the *Editable Intensity Range* function. Manual segmentation was then performed using the *Paint* tool in the *Segment Editor* module on a slice-by-slice (2D) basis. Final infarct core masks were generated by reconstructing 3D volumes from the manually annotated 2D slices for each individual animal.

### Peri-infarct analysis

Peri-infarct analysis was performed in 25 µm isotropic space using the individual infarct core masks described above. The analysis was restricted to isocortical regions, which were automatically identified and filtered as part of the image-analysis pipeline, with the corpus callosum defining the anatomical boundary towards deeper brain structures. Starting from the infarct boundary, 100 consecutive three-dimensional peri-infarct zones were generated by iteratively dilating the infarct core mask 100 times and labelling the zones 1-100. At each iteration, the new zone was restricted to the isocortex using an isocortical mask. Each zone corresponded to one 25 µm isotropic voxel layer, thereby extending the peri-infarct analysis up to 2.5 mm into the surrounding isocortical tissue. IBA1 volume fraction and mean *Hexb* and *Trem2* signal intensities were quantified as a function of distance from the infarct boundary within these zones. For statistical comparisons, the peri-infarct zones were further grouped into three distance bins, with bin 1 representing tissue closest to the infarct core and bin 3 representing the most distal peri-infarct compartment. Because the peri-infarct zone is defined relative to the infarct, this analysis compared 1, 7 and 14 dpi without a control group.

### IBA1 volume fraction

For each sample, the IBA1 segmentation model was used to predict the IBA1^+^ signal in the whole brain and converted into a binary 3D mask. Connected-components-3D (CC3D, version 3.28.0) was used to remove components smaller than 3 voxels (18-connectivity dust filter). The cleaned segmentation mask was then down-sampled to atlas resolution (25 μm isotropic) such that each foreground voxel in the raw space was accumulated into the corresponding atlas voxel. The resulting image was a count-map of IBA1^+^ voxels in atlas resolution reflecting count of IBA1^+^ signal in raw resolution. Region-wise volume fraction was then calculated for all brain regions as the percentage of the region volume covered by IBA1^+^ signal.

### IBA1, Hexb, and Trem2 mean intensity

In addition to the volume fraction, the mean intensity within the segmentation mask was quantified by masking the raw signal with the binary mask, which was then down-sampled to atlas resolution and quantified in all brain regions. For IBA1, the mean intensity was quantified within the IBA1^+^ segmentation. For both *Hexb* and *Trem2*, the mean intensity was quantified within the *Hexb^+^* segmentation.

### Region-wise analysis

Region-wise values were extracted separately for ipsilateral and contralateral hemispheres for all Allen Mouse Brain Atlas regions at the lowest hierarchical level, corresponding to 669 brain regions in each hemisphere. For each sample, the overlap between region and infarct core was calculated. If the infarct core occupied more than 1.5% of the region volume, this sample was excluded from analysis in this region. If a region was excluded in 3 or more samples in a group, then the region was excluded for analysis. Changes relative to control were expressed as differences in percentage of points for volume fraction and as log2 fold change for mean intensity.

### Statistical analysis

For the region-wise analysis, each brain region and hemisphere was analysed separately. A general linear model was fitted using all available samples from the four experimental groups. Gaussian models were used for coverage measurements and negative-binomial models for mean intensity measurements. Pairwise differences between all groups were assessed using Tukey post-hoc contrasts giving six comparisons per region (1, 7 and 14 dpi versus control; 7 versus 1 dpi; 14 versus 1 dpi; 14 versus 7 dpi). P-values were subsequently adjusted across regions using the Benjamini-Hochberg false discovery rate (FDR) procedure, and adjusted p ≤ 0.05 was considered significant. Statistics were performed in Python 3.12 using statsmodels v0.14.4 and scipy.stats v1.15.3

For peri-infarct analysis, normality was assessed using the Shapiro–Wilk test. For datasets passing normality, one-way ANOVA was used for multiple group comparisons, followed by Tukey’s post hoc test. For non-normally distributed datasets, the Kruskal-Wallis test was applied, followed by Dunn’s post hoc multiple comparisons test. Statistical significance was defined as p < 0.05 (*), p < 0.01 (**), p < 0.001 (***). Data are presented as mean ± SEM, and analyses were performed using GraphPad Prism 10.5.0.

## Results

### Whole-brain 3D imaging enables spatial analysis of microglia-associated marker expression after pMCAO

To characterise the spatiotemporal neuroinflammatory dynamics in the pMCAO mouse model of ischemic stroke, we developed an end-to-end quantitative 3D whole-brain imaging framework, integrating LSFM of microglia markers detected at high spatial resolution by ISH and IHC, followed by artificial intelligence (AI)-based image analysis to quantify changes in gene expression and microglia across >800 brain regions (Figure 1A-C). Mice were euthanized at 1, 7, or 14 dpi, enabling us to assess both early peri-infarct changes and delayed responses (Figure 1A).

**Figure 1.**
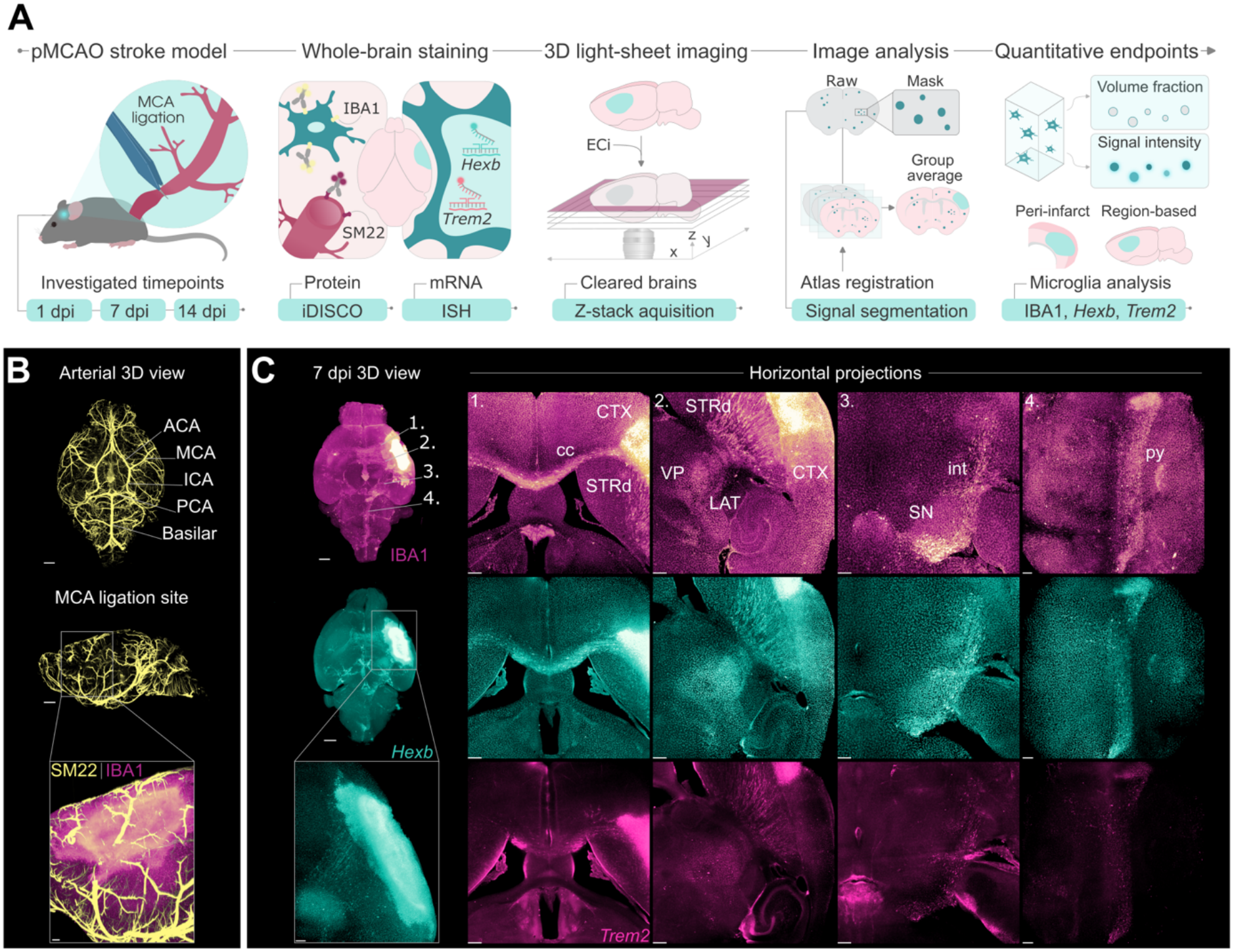
Whole-brain imaging of microglia and vasculature in the pMCAO stroke model. **(A)** Experimental workflow. Brains were collected at 1, 7 and 14 dpi following pMCAO and processed either for whole-brain immunostaining using iDISCO to label microglia (IBA1) and arteries (SM22a), or for whole-brain mRNA staining using ISH to detect the microglial transcripts *Hexb* and *Trem2*. Cleared brains were imaged by LSFM. IBA1 and *Hexb* signals were segmented and registered to a reference brain atlas, and microglial volume fraction (IBA1) and mean signal intensity (IBA1, *Hexb*, *Trem2*) were quantified in individual brain regions and in the peri-infarct area. (**B**) Maximum-intensity projections of SM22a staining in a representative brain at 7 dpi, showing the arterial network (upper panel), the MCA ligation site (middle panel) and a magnified view with IBA1 at the infarct core (lower panel). (**C**) Maximum-intensity projections of representative brains at 7 dpi showing whole-brain IBA1 and *Hexb*, with a magnified view of *Hexb* in the ischemic core (scale bar 300 µm). Horizontal projections at four dorsoventral levels (1: 100 µm; 2: 100 µm; 3: 200 µm; 4: 800 µm) are shown for IBA1, *Hexb* and *Trem2*. Scale bars represent 1000 µm for whole-brain views and 100 µm for magnified views. Abbreviations: ACA, anterior cerebral artery; cc, corpus callosum; CTX, cerebral cortex; ECi, ethyl cinnamate; ICA, internal carotid artery; int, internal capsule; LAT, lateral group of the dorsal thalamus; MCA, middle cerebral artery; PCA, posterior cerebral artery; py, pyramid; SN, substantia nigra; STRd, striatum, dorsal region; VP, ventral posterior complex of the thalamus.

For detection of *Hexb* and *Trem2* mRNA, whole-brain ISH was performed using a protocol optimized to achieve uniform HCR probe penetration and signal across the entire brain (Figure 1C). Brain samples designated for IHC were processed using a modified iDISCO-based protocol, enabling whole-brain immunolabelling of IBA1 and SM22a (Figure 1B). Applying these methods to brains collected at 7 dpi revealed strong IBA1 and *Hexb* signals in the infarct region but also indicated propagation of the inflammatory signal to more distant regions and fiber tracts (Figure 1C). This was further supported by *Trem2* upregulation in the same regions (Figure 1C). SM22a staining visualized the arterial network and enabled us to confirm MCA ligation in individual animals (Figure 1B). Collectively, these data demonstrate the suitability of the developed method to visualize neuroinflammation across the brain and lay the foundation for subsequent quantitative analyses.

We established a deep learning-based workflow for segmenting microglia based on IBA1 and *Hexb* signals (Figure 2A-G; see Materials and methods section for details). The pipeline consisted of sequential steps, starting from data exploration and automated selection of representative patches from the large 3D imaging volumes (Figure 2A). The patches were selected to cover a broad range of signal, based on information content, blurriness, and darkness (Figure 2B). The selected patches were used for initial manual annotation, segmentation, and U-Net model training (Figure 2C). The model performance was subsequently visually evaluated on unseen data using whole brain segmentations. For the final analysis, the segmented signal was mapped to a mouse brain atlas coordinate system, applying corrections for brain volume differences arising during the sample preparation process and adjusting for chromatic aberrations and channel alignment (Figure 2D). Collectively, these steps enabled us to quantify the IBA1 volume fraction within >800 Allen Mouse Brain Atlas regions [45], as well as quantify the intensities of the IBA1, *Hexb*, and *Trem2* signals (Figure 2E, F). For peri-infarct zone analysis, we established a separate workflow, independent of region coordinates. The ischemic infarct core could be readily visualized in tissue autofluorescence. To quantify the signal around the infarct core, we divided the surrounding isocortical tissue into 100 zones, at 25 μm intervals extending from the infarct core (Figure 2G).

**Figure 2.**
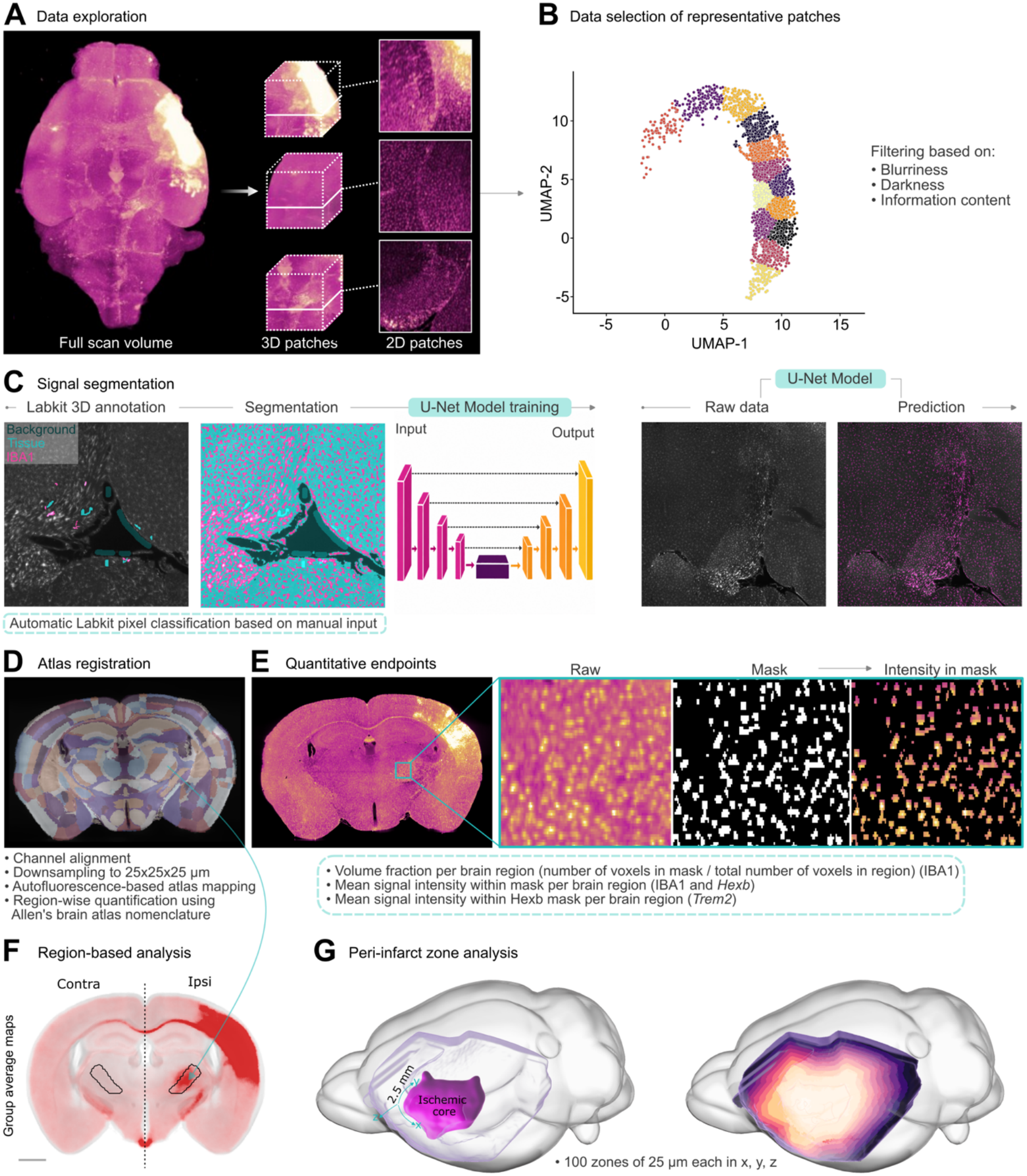
AI-assisted workflow for whole-brain image analysis and quantification of microglia-associated signals. (**A**) Data exploration. Whole-brain light-sheet datasets were subdivided into three-dimensional patches, shown here with corresponding two-dimensional views. (**B**) Selection of representative patches. Patches were filtered based on blurriness, darkness and information content, encoded with an image encoder and visualized by UMAP; the patch closest to each k-means cluster centre was selected for annotation. (**C**) Signal segmentation. Voxels were annotated semi-automatically in Labkit (background, tissue, signal) and used to train a 3D U-Net model, which was applied to the raw datasets to generate whole-brain segmentation masks. (**D**) Atlas registration. After channel alignment and down-sampling to 25 × 25 × 25 µm, brain volumes were registered to the Allen Mouse Brain Atlas using the autofluorescence channel. (**E**) Quantitative endpoints: volume fraction per brain region (IBA1), mean signal intensity within the segmentation mask (IBA1 and *Hexb*), and mean *Trem2* intensity within the *Hexb* mask. (**F**) Region-based analysis. Group-average maps were quantified for each annotated brain region in the ipsilateral and contralateral hemispheres. (**G**) Peri-infarct zone analysis. The infarct core was segmented manually, and 100 concentric zones of 25 µm each were generated, extending 2.5 mm from the ischemic core. Abbreviations: Contra, contralateral; Ipsi, ipsilateral; UMAP, Uniform Manifold Approximation and Projection.

### Peri-infarct analysis reveals a distance-dependent marker gradient peaking during the subacute phase

We proceeded to study the spatial dynamics of neuroinflammation in the peri-infarct region (Figure 3). For this purpose, the infarct core was identified and the fluorescent signal characterized in the 3D space around the core (Figure 3D; see Materials and methods for details).

**Figure 3.**
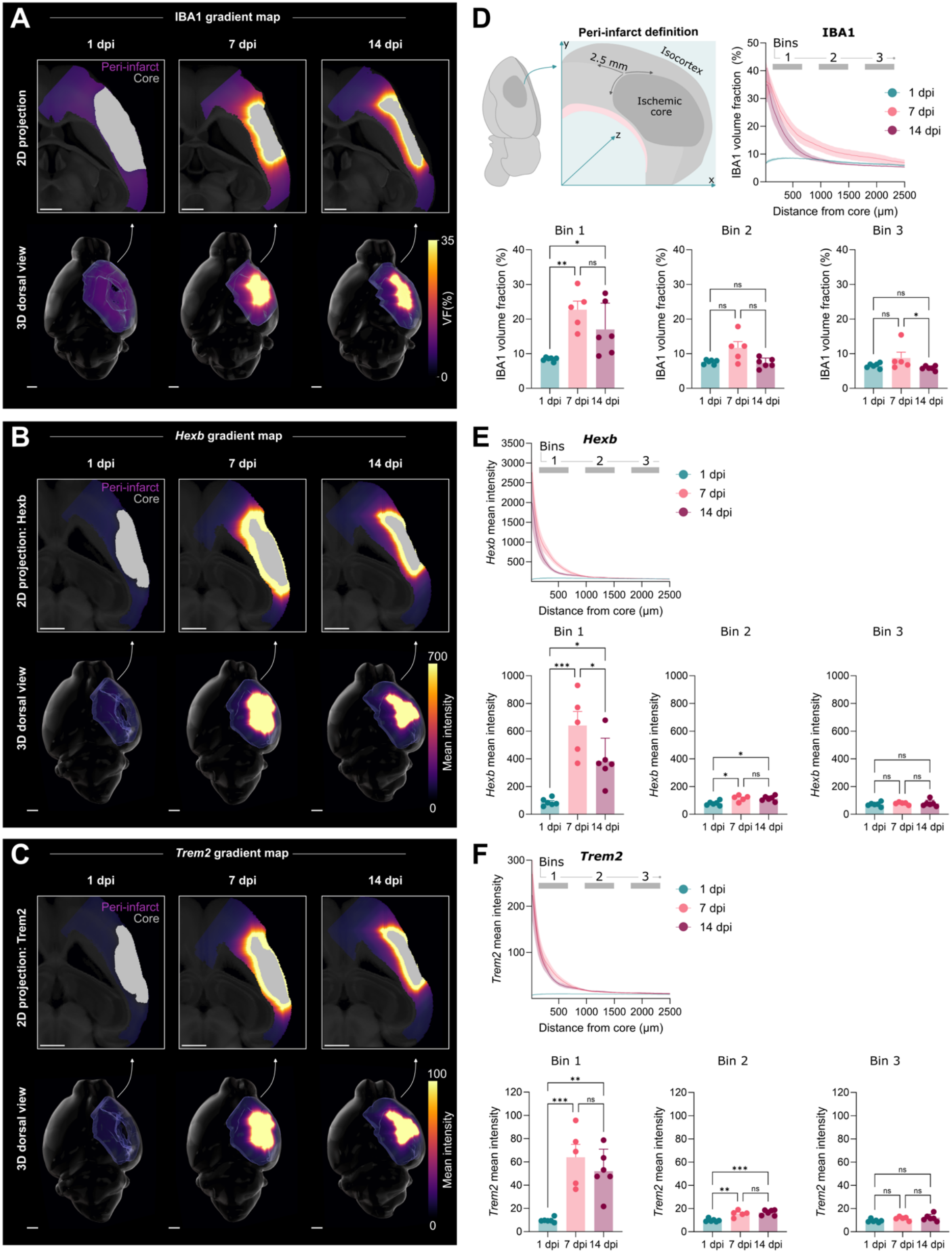
Temporal dynamics of microglial enrichment in the peri-infarct region. (**A–C**) Group-averaged gradient maps of IBA1 volume fraction (**A**), *Hexb* mean intensity (**B**) and *Trem2* mean intensity (**C**) in the peri-infarct region at 1, 7 and 14 dpi, shown as 2D projections (upper panels) and 3D dorsal views (lower panels); the infarct core is shown in grey. (**D**) Peri-infarct analysis strategy. Within the isocortex, 100 zones of 25 µm were generated from the infarct boundary, extending 2.5 mm from the ischemic core and grouped into three distance bins. The line plot shows IBA1 volume fraction as a function of distance from core at each timepoint, and the bar plots summarize IBA1 volume fraction in bins 1–3. (**E, F**) *Hexb* (**E**) and *Trem2* (**F**) mean intensity as a function of distance from core (line plots) and per bin (bar plots). Data are presented as mean ± SEM, and dots represent individual animals. Groups were compared by one-way ANOVA with Tukey’s post hoc test or Kruskal–Wallis test with Dunn’s post hoc test: p < 0.05 (*), p < 0.01 (**), p < 0.001 (***); ns, not significant. Scale bars, 1000 μm. Abbreviations: dpi, days post-infarction; VF, volume fraction.

IBA1 volume fraction, as a proxy for microglial abundance, showed a spatial gradient across the peri-infarct area (Figure 3A, D). The strongest effects were detected closest to the infarct core (bin 1), where IBA1 volume fraction was markedly increased at both 7 and 14 dpi compared with 1 dpi, indicating that IBA1 immunoreactivity accumulated preferentially in tissue immediately surrounding the infarct. The response decreased with increasing distance from the ischemic core. Across the peri-infarct area, IBA1 volume fraction tended to be higher at 7 dpi than at 14 dpi, reaching statistical significance in the most distal bin. Thus, the local IBA1 response peaked during the subacute phase and followed a spatial gradient from the infarct border into the surrounding tissue.

For the analysis of *Hexb* and *Trem2* expression data we used fluorescence signal intensity as a measure of transcript expression (Figure 3B, C, E, F). The pattern for *Hexb* mean intensity followed that of IBA1 volume fraction, although the significant increase extended further from the infarct (bins 1 and 2) (Figure 3B, E). Mean *Hexb* intensity was higher at 7 and 14 dpi than at 1 dpi in the two bins closest to the infarct core, while no significant temporal difference was detected in the most distal bin. In the innermost bin, *Hexb* mean intensity was also higher at 7 dpi than at 14 dpi, indicating that the *Hexb* response, like the IBA1 response, was most pronounced in the subacute phase close to the lesion. *Trem2* mean intensity showed a similar pattern to *Hexb*, with increased signal at 7 and 14 dpi compared with 1 dpi in the peri-infarct bins closest to the infarct core, whereas the most distal peri-infarct compartment showed no significant change (Figure 3C, F). However, the difference between 7 and 14 dpi in the innermost bin was not significant for *Trem2*.

Taken together, the peri-infarct analyses demonstrated that IBA1, *Hexb*, and *Trem2* all increased in a distance-dependent manner around the infarct, with the strongest responses adjacent to the core and a general peak or plateau during the subacute phase.

### Whole-brain IBA1 mapping identifies secondary responses in thalamic nuclei and fiber tracts

Having established the local peri-infarct response, we next used the whole-brain dataset to map brain-wide changes in IBA1 immunoreactivity (Figure 4A-C). Significant ipsilateral changes in IBA1^+^ volume fraction and mean intensity relative to control were detected in all major brain divisions, except the cerebellum (Figure 4C; Figure 5A, B; and Additional file 1).

**Figure 4.**
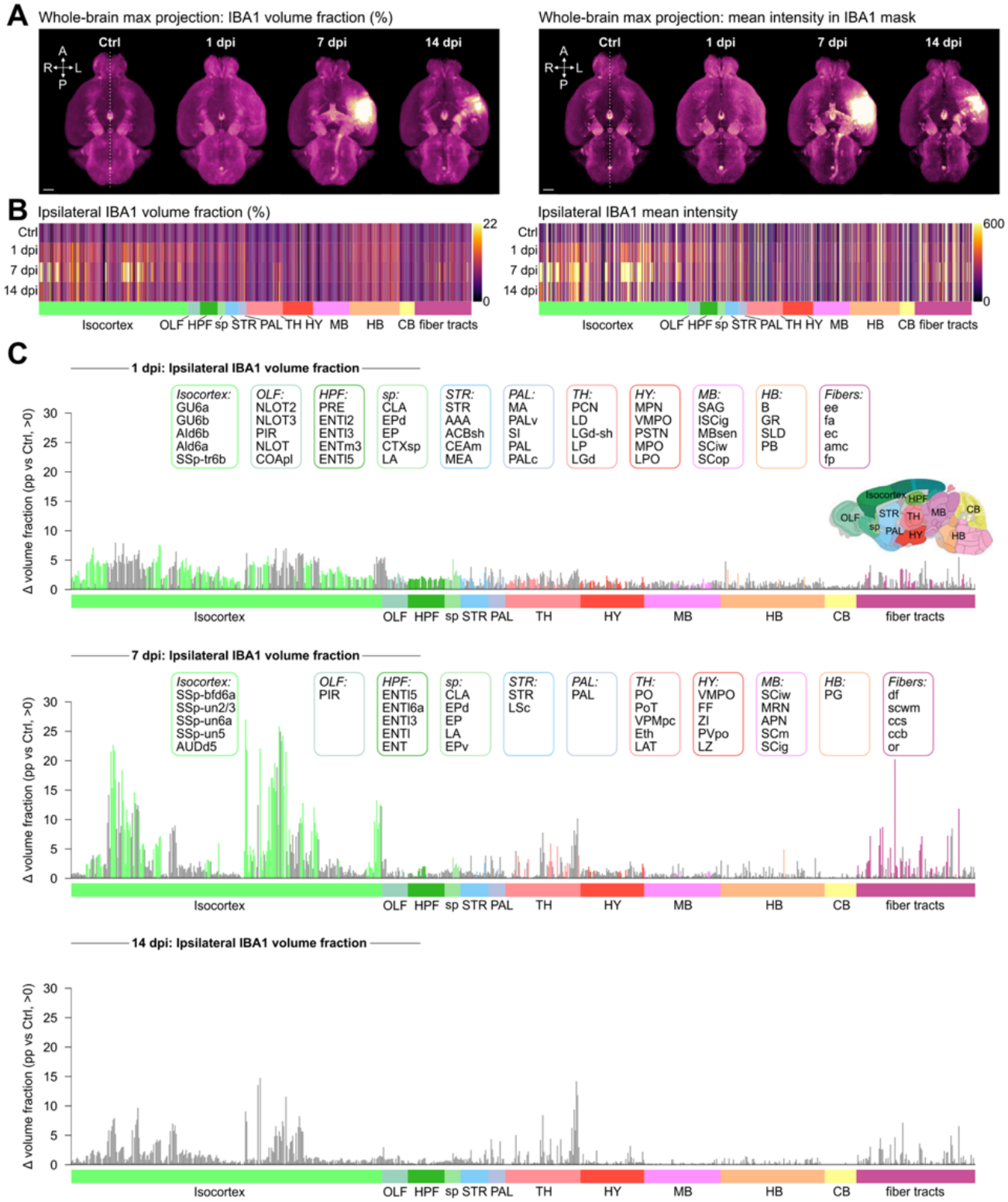
Spatiotemporal characterization of region-wise IBA1^+^ cell volume fraction and signal intensity at three post-stroke timepoints. (**A**) Group-average whole-brain maximum projections of IBA1 volume fraction (left) and IBA1 mean intensity within the IBA1 mask (right) in control mice and at 1, 7 and 14 dpi. Scale bar, 1000 µm. (**B**) Heatmaps of ipsilateral IBA1 volume fraction (%, left) and mean intensity (arbitrary units, right). Rows represent groups, and columns represent individual brain regions ordered by metaregion. (**C**) Manhattan-style plots of the change in ipsilateral IBA1 volume fraction relative to control at 1, 7 and 14 dpi, expressed in percentage points (pp; only increases are shown). Each stem represents one brain region; regions with significant changes (FDR-corrected p ≤ 0.05) are shown in metaregion colours and non-significant regions in grey. Boxes list the regions with the largest significant increases within each metaregion. Regions within the infarct core were excluded. Abbreviations: A, anterior; CB, cerebellum; HB, hindbrain; HPF, hippocampal formation; HY, hypothalamus; MB, midbrain; OLF, olfactory areas; PAL, pallidum; sp, cortical subplate; STR, striatum; TH, thalamus; Ctrl, control; L, left; P, posterior; R, right. Other brain region abbreviations follow the Allen Mouse Brain Atlas nomenclature.

**Figure 5.**
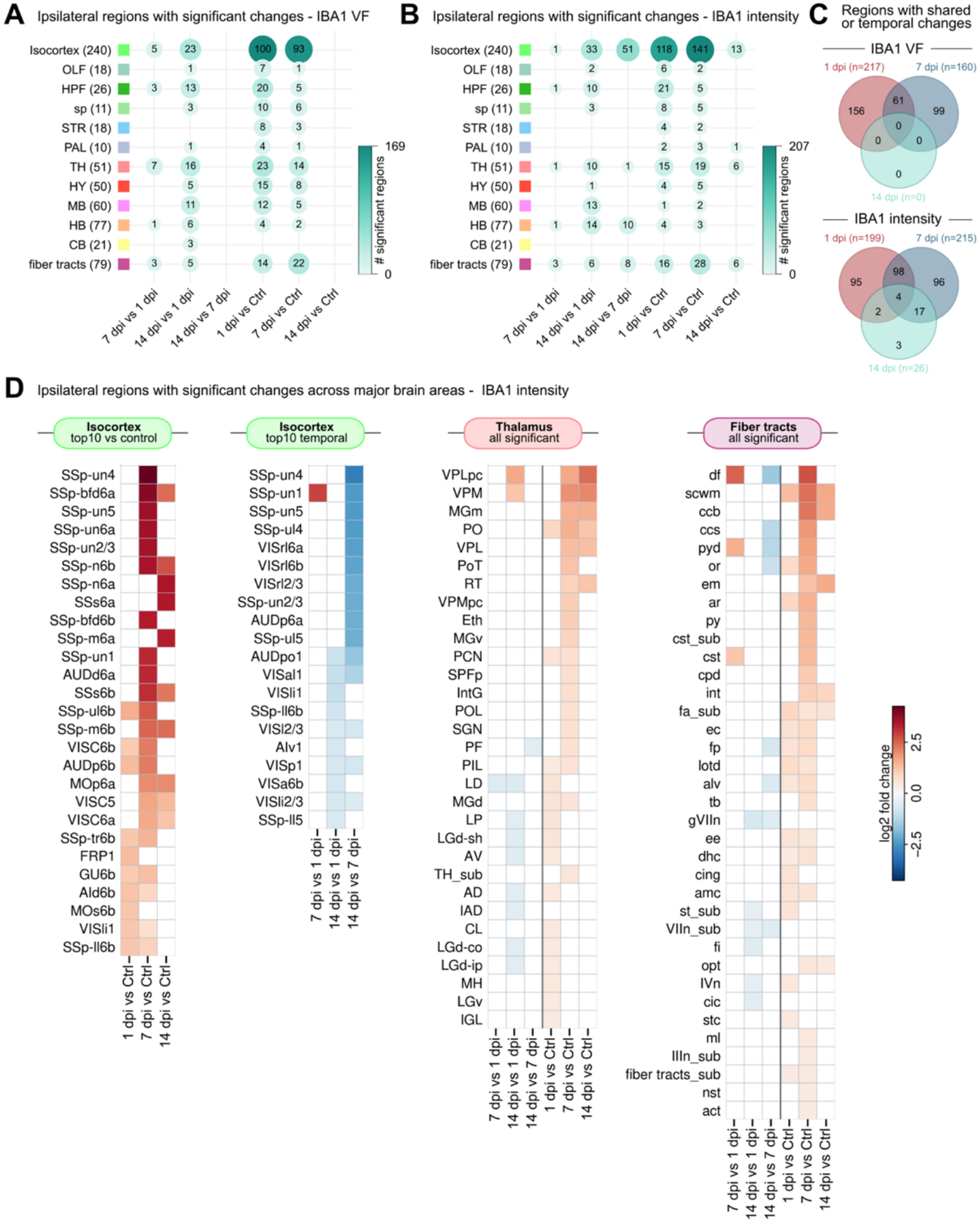
Number, overlap and direction of significant region-wise IBA1 changes. (**A, B**) Bubble plots showing the number of ipsilateral brain regions with significant changes in IBA1 volume fraction (**A**) and mean intensity (**B**) per metaregion for each group comparison. The total number of regions per metaregion is given in parentheses; bubble size and colour reflect the number of significant regions. (**C**) Venn diagrams of ipsilateral regions with significant increases relative to control at 1, 7 and 14 dpi for IBA1 volume fraction (upper) and mean intensity (lower). (**D**) Matrix plots of significant changes in ipsilateral IBA1 mean intensity for the ten isocortical regions with the largest changes relative to control for each group comparison, the ten isocortical regions with the largest temporal changes for each group comparison, and all significant thalamic and fiber tract regions. Rows represent brain regions and columns represent group comparisons. Coloured squares indicate significant differences (FDR-corrected p ≤ 0.05), with colour intensity showing the log2 fold change; red indicates higher and blue lower values in the first group of the comparison (e.g., 7 dpi in “7 dpi vs 1 dpi”); white indicates no significant difference. Abbreviations: CB, cerebellum; HB, hindbrain; HPF, hippocampal formation; HY, hypothalamus; MB, midbrain; OLF, olfactory areas; PAL, pallidum; sp, cortical subplate; STR, striatum; TH, thalamus; Ctrl, control; dpi, days post-infarction; VF, volume fraction. Other brain region abbreviations follow the Allen Mouse Brain Atlas nomenclature.

### Isocortex

Extensive changes in IBA1^+^ volume fraction were observed in the isocortex. Of the 240 isocortical atlas subdivisions analysed, 100 showed a significant increase at 1 dpi and 93 at 7 dpi, compared with control, whereas none reached significance at 14 dpi (Figure 4C; Figure 5A). At 1 dpi, the increase remained below 10 percentage points (pp) in all significantly regulated isocortical regions. By contrast, increases exceeding 20 pp were observed in several regions at 7 dpi. The 1 dpi response was therefore spatially broad but relatively moderate, with prominent involvement of the gustatory, agranular insular, orbitofrontal, and motor cortical regions (Figure 4C; Additional file 2C). At 7 dpi, larger effects were observed, particularly in the somatosensory and auditory cortex (Figure 4C). Notably, only 30 of the isocortical regions that reached significance in the analysis were shared between 1 and 7 dpi, whereas 70 were significant only at 1 dpi and 63 only at 7 dpi (Additional file 2A). These findings indicate a marked temporal redistribution of the cortical IBA1 response rather than uniform persistence within the same regions. Across all brain regions, only 61 regions showed increased volume fraction at both 1 and 7 dpi, whereas 156 were significant only at 1 dpi and 99 only at 7 dpi (Figure 5C).

Analysis of IBA1 mean intensity identified significant increases in 118 isocortical regions at 1 dpi, 141 at 7 dpi, and 13 at 14 dpi (Figure 5B, D; Additional files 1B and 2B). The regional correspondence between the two measurements was high: 93 of the 100 regions that showed increased IBA1^+^ volume fraction at 1 dpi also showed increased mean intensity, and all 93 regions with increased volume fraction at 7 dpi showed increased intensity. Mean intensity additionally identified changes in regions without a significant volume-fraction increase and remained elevated in a subset of regions at 14 dpi, when no volume-fraction changes survived FDR correction. Thus, the two measurements identify a broadly concordant anatomical response, while suggesting that increased IBA1 signal can persist after the expansion of IBA1^+^ volume is no longer detectable.

### Thalamus

Extensive increases in IBA1^+^ volume fraction were also observed in the thalamus. Of the 51 thalamic atlas subdivisions analysed, 23 showed a significant increase at 1 dpi and 14 at 7 dpi (Figure 5A). As in the isocortex, there was limited overlap between the two timepoints: only 4 thalamic regions were significantly increased both at 1 and 7 dpi (Additional file 2A). The early response included lateral and visual-associated thalamic regions, whereas the later pattern involved posterior, somatosensory and auditory-associated nuclei (Figure 4C; Additional file 2C and 3). IBA1 mean intensity was significantly increased in 15 thalamic regions at 1 dpi, 19 at 7 dpi, and 6 at 14 dpi (Figure 5B, D and Additional file 3). The number of significant thalamic intensity changes therefore peaked at 7 dpi, and a smaller subset persisted at 14 dpi after the volume-fraction changes had resolved. The hypothalamus, hippocampal formation, and midbrain also showed predominantly early or transient changes (Figure 5A, B). In these regions, as well as in the thalamus, increases in IBA1^+^ volume fraction remained below 10 pp at 7 dpi.

### Fiber tracts

Prominent changes in IBA1^+^ volume fraction were detected in fiber tracts. At 1 dpi, 14 of the 79 fiber tract atlas subdivisions showed a significant increase in IBA1^+^ volume fraction. This increased to 22 regions at 7 dpi, whereas none remained significant at 14 dpi (Figure 5A). Five fiber tract regions were shared between 1 and 7 dpi (Additional file 2A, C). Fiber tracts showing increased IBA1^+^ volume fraction included callosal regions, such as the body and splenium of the corpus callosum (ccb and ccs, respectively), and regions associated with descending corticospinal projections, including the pyramidal decussation (pyd) (Figure 4C and Additional files 2C and 4A-F).

For IBA1 mean intensity, 16 fiber tract regions were significant at 1 dpi, 28 at 7 dpi, and 6 at 14 dpi (Figure 5B). Thus, more fiber tract regions were significantly altered at 7 dpi than at 1 dpi for both measurements, and intensity changes persisted in a subset of tracts at 14 dpi. In comparison to volume fraction analysis, IBA1 intensity analysis revealed upregulation in additional fiber tracts across analyzed time points. Prominent changes were observed in the supracallosal white matter (scwm) across all time points for intensity whereas a significant change was observed for volume fraction only at 7 dpi (Figure 5D and Additional files 2C and 4B). Increased IBA1 intensity was observed in ccb at 14 dpi, whereas volume fraction change was no longer significant (Figure 5D and Additional files 2C and 4C). Similar changes were observed for several other fiber tracts, suggesting prominent and sustained upregulation of IBA1 expression, independent of spatial distribution.

Together, these analyses reveal a dynamic, regionally heterogeneous IBA1 response following pMCAO. The response was characterized by early widespread cortical and thalamic changes, later pronounced involvement of sensory cortical regions and selected fiber tracts, and subsequent resolution of volume fraction changes alongside persistent intensity changes in a smaller subset of regions.

### Direct comparisons between time points reveal region-specific IBA1 dynamics

To distinguish direct temporal changes within brain regions, we compared IBA1^+^ volume fraction and mean intensity between 1, 7 and 14 dpi (Figure 5A, B, D; Additional file 2C). These analyses revealed simultaneous resolution and progression across different anatomical compartments. Changes in IBA1-positive volume and signal intensity overlapped only partially, indicating that the two measurements captured related but distinct aspects of the inflammatory response.

### Isocortex

Between 1 and 7 dpi, five isocortical regions showed a significant reduction in IBA1-positive volume fraction, whereas no region showed a significant increase (Figure 5A; Additional file 2C). Even though reductions were significant for volume fraction they remained modest in absolute magnitude with largest changes in the agranular insular area, ventral part, layer 2/3 (AIv2/3; −2.41 pp), anterior cingulate area, dorsal part, layer 6b (ACAd6b; −2.24 pp) and infralimbic area, layer 6b (ILA6b; −2.05 pp). None of these regions showed a corresponding significant change in mean intensity. Conversely, mean intensity increased by 637% in the primary somatosensory area, unassigned, layer 1 (SSp-un1; Figure 5D), without a significant direct change in volume fraction. Thus, development of the somatosensory response was more apparent from IBA1 signal intensity than from expansion of the IBA1-positive volume.

Resolution of the cortical response was more pronounced by 14 dpi. Relative to 1 dpi, IBA1^+^ volume fraction was significantly reduced in 23 isocortical regions and mean intensity in 33 regions (Figure 5A, B). Seventeen regions showed concordant decreases in both measurements (Figure 5D; Additional file 2C). These included the agranular insular area, dorsal part, layer 6b (AId6b; −4.60 pp in volume fraction and −36% intensity), agranular insular area, dorsal part, layer 2/3 (AId2/3; −3.56 pp and −26%), AIv2/3 (−3.49 pp and −32%), primary somatosensory area, lower limb, layer 5 (SSp-ll5; −3.37 pp and −37%). Mean-intensity analysis additionally identified substantial decreases without significant volume-fraction changes in the laterointermediate visual area, layer 1 (VISli1; −49%), anterolateral visual area, layer 1 (VISal1; −49%) and posterior auditory area, layer 1 (AUDpo1; −47%) (Figure 5D and Additional file 2C).

Direct comparison of 7 and 14 dpi further identified significant intensity reductions in 51 isocortical regions (Figure 5B, D). The largest decreases occurred in somatosensory regions, including the primary somatosensory area, unassigned, layer 4 (SSp-un4; −87%), layer 2/3 (SSp-un2/3; −77%) and layer 5 (SSp-un5; −81%). These findings demonstrate that the pronounced somatosensory and auditory cortical intensity response at 7 dpi was largely transient.

### Thalamus

A similar attenuation was observed in the thalamus. Between 1 and 7 dpi, seven thalamic regions showed a significant reduction in IBA1-positive volume fraction (Figure 5A; Additional file 2C). The decrease was modest but largest in the lateral dorsal nucleus of the thalamus (LD; −2.09 pp), dorsal part of the lateral geniculate complex, core (LGd-co; −1.69 pp) and anteroventral nucleus of the thalamus (AV; −1.20 pp). Of these regions, only LD also showed a significant reduction in mean intensity, decreasing by 32% (Figure 5D and Additional file 3E, F).

Relative to 1 dpi, 16 thalamic regions had significantly lower IBA1-positive volume fractions at 14 dpi (Figure 5A and Additional file 3E, F). Five of these showed concordant intensity decreases: LD, LGd-co, the interanterodorsal nucleus of the thalamus (IAD), lateral posterior nucleus of the thalamus (LP) and AV. Mean intensity decreased by 27–33% across these regions, supporting resolution of the early lateral, visual-associated and anterior thalamic response. However, mean-intensity analysis identified a distinct response in somatosensory thalamic nuclei that was not detected by volume-fraction analysis. Between 1 and 14 dpi, intensity increased by 206% in the ventral posterolateral nucleus of the thalamus, parvicellular part (VPLpc), and by 129% in the ventral posteromedial nucleus of the thalamus (VPM) (Figure 5D; Additional file 3A-C). Neither region showed a significant direct change in IBA1-positive volume fraction. The thalamic response therefore did not resolve uniformly: early lateral and anterior changes declined, whereas pronounced intensity elevations persisted or developed in somatosensory relay nuclei without detectable expansion of the IBA1-positive tissue compartment.

### Fiber tracts

Fiber tracts showed a contrasting temporal profile during the first week (Figure 5D and Additional file 2C). In the dorsal fornix (df), IBA1-positive volume fraction increased from 7.62% at 1 dpi to 27.40% at 7 dpi, corresponding to an increase of 19.78 percentage points. This was accompanied by a 478% increase in mean intensity, providing strong evidence for both spatial expansion and increased IBA1 signal within the df (Additional file 4A). Volume fraction also increased in the cerebral peduncle (cpd), from 5.90% to 8.98% (+3.08 pp), although the corresponding intensity change did not reach significance (Additional file 2C).

Conversely, large intensity increases occurred in the corticospinal tract (cst; +121%) and pyd (+187%) without significant direct changes in volume fraction between 1 and 7 dpi (Figure 5D and Additional file 4E, F). A modest reduction in volume fraction was observed in the stria terminalis subdivision (st_sub), from 6.52% to 5.24% (−1.27 pp), without a corresponding intensity change.

The fiber-tract intensity response subsequently declined. Between 7 and 14 dpi, significant intensity reductions occurred in eight fiber-tract regions, including the df (−67%), pyd (−56%), ccs (−55%) and optic radiation (or; −49%) (Figure 5D and Additional file 4A, D, E). Relative to 1 dpi, five fiber-tract regions showed reduced volume fraction at 14 dpi and six showed reduced intensity (Figure 5A, B). Concordant decreases occurred in the inferior colliculus commissure (cic), genu of the facial nerve (gVIIn) and st_sub, in which intensity decreased by 26–37%. Together, these findings indicate that the prominent fiber-tract response developed during the first week and largely subsided thereafter.

At 7 dpi, the supra-callosal cerebral white matter (scwm) showed an 11.75-pp increase in IBA1-positive volume fraction relative to control in the ipsilateral hemisphere (Figure 4C). The scwm was also the only brain region showing a significant contralateral increase in IBA1^+^ volume fraction at 7 dpi (+5.19 pp) (Additional file 4B), indicating a limited bilateral white-matter response despite the predominantly ipsilateral distribution of the broader IBA1 changes. Contralateral IBA1 mean intensity was also significantly increased at 7 dpi relative to control in the df, scwm, ccb, and ccs (Additional file 4A-D).

Collectively, the direct temporal comparisons demonstrate that IBA1-positive volume fraction and mean intensity capture related but distinct components of the response to pMCAO. Concordant increases in both measurements were particularly evident in the df, whereas pronounced intensity changes without significant expansion of IBA1-positive volume occurred in the somatosensory cortex, corticospinal pathways and somatosensory thalamic nuclei. These findings reveal a dynamic response characterised by early cortical and thalamic changes, progressive involvement of selected fiber tracts and somatosensory regions during the first week, and extensive but regionally heterogeneous resolution by 14 dpi.

### Whole-brain Hexb and Trem2 mRNA imaging reveals delayed transcriptional changes in regions identified by IBA1 mapping

Because IBA1 immunoreactivity is abundant also in the healthy brain, we next assessed microglia-associated gene expression at the mRNA level (Figure 6). We used *Hexb* as a microglia-enriched transcript that is stably expressed across microglial states, and *Trem2* as a marker associated with injury-responsive and phagocytosis-related microglial programmes.

**Figure 6.**
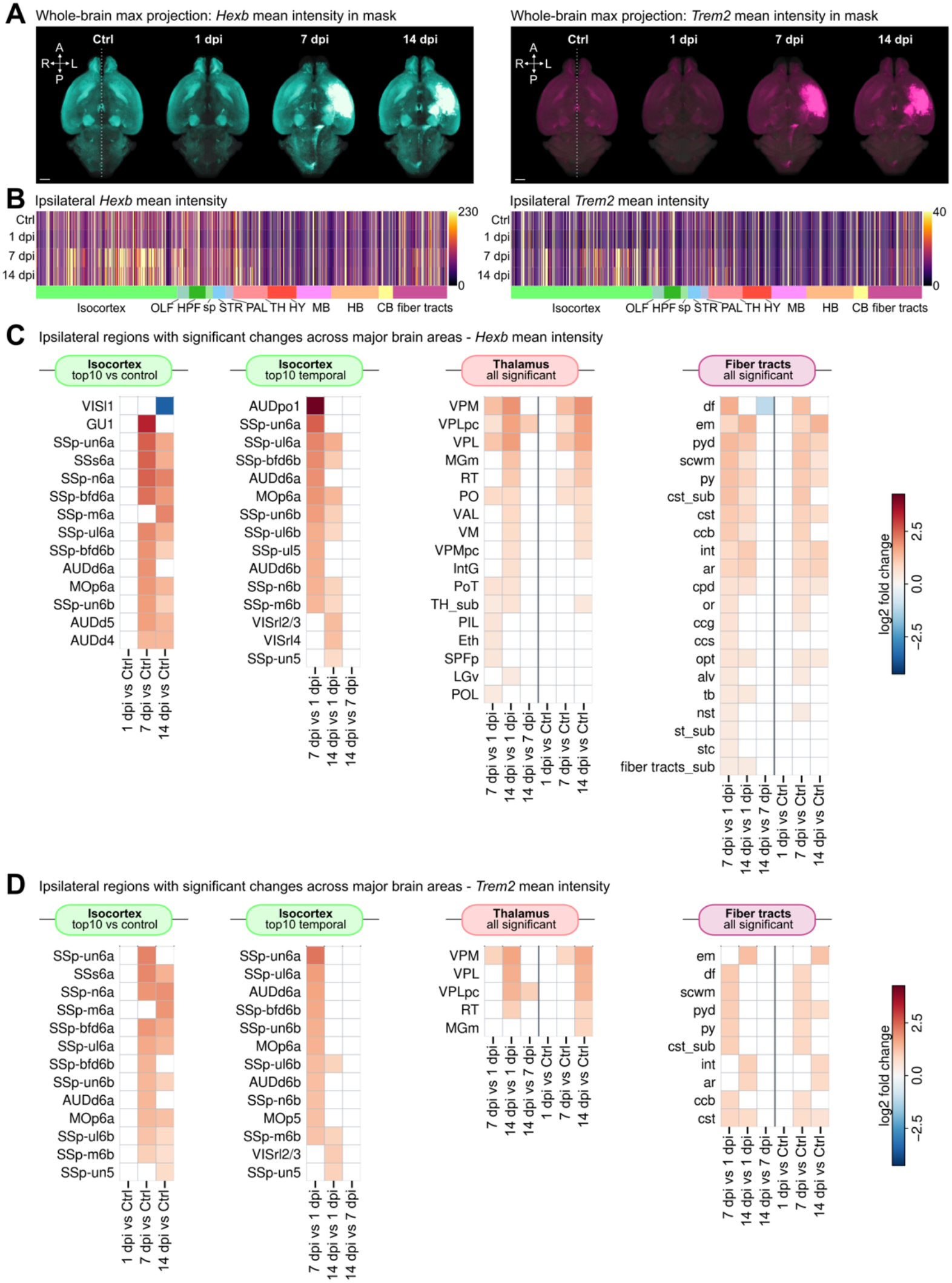
Region-wise *Hexb* and *Trem2* signal intensity at three post-stroke timepoints. (**A**) Group-average whole-brain maximum projections of *Hexb* (left) and *Trem2* (right) mean intensity within the *Hexb* mask in control mice and at 1, 7 and 14 dpi. Scale bars, 1000 µm. (**B**) Heatmaps of ipsilateral *Hexb* (left) and *Trem2* (right) mean intensity (arbitrary units). Rows represent groups, and columns represent individual brain regions ordered by metaregion. (**C, D**) Matrix plots of significant changes in ipsilateral *Hexb* (**C**) and *Trem2* (**D**) mean intensity for the isocortical regions with the largest changes relative to control and over time, and all significant thalamic and fiber-tract regions. Rows represent brain regions and columns represent group comparisons. Coloured squares indicate significant differences (FDR-corrected p ≤ 0.05), with colour intensity showing the log2 fold change; red indicates higher and blue lower values in the first group of the comparison (e.g., 7 dpi in “7 dpi vs 1 dpi”); white indicates no significant difference. Regions within the infarct core were excluded. Abbreviations: A, anterior; CB, cerebellum; HB, hindbrain; HPF, hippocampal formation; HY, hypothalamus; MB, midbrain; OLF, olfactory areas; PAL, pallidum; sp, cortical subplate; STR, striatum; TH, thalamus; Ctrl, control; dpi, days post-infarction; L, left; P, posterior; R, right. Other brain region abbreviations follow the Allen Mouse Brain Atlas nomenclature.

### Progressive Hexb upregulation across the subacute and early chronic phases following pMCAO

Whole-brain analysis showed that changes in ipsilateral *Hexb* mean intensity involved most major brain divisions, with particularly prominent responses in the isocortex, thalamus and fiber tracts, but no significant changes in the cerebellum (Figure 6A-C). At 1 dpi, no regions showed significant changes relative to control. By 7 dpi, 64 regions were significantly altered relative to control, including 33 isocortical regions, five thalamic regions and 16 fiber tract regions (Additional file 5). At 14 dpi, 44 regions were significantly altered relative to control, comprising 20 isocortical regions, 10 thalamic regions and nine fiber tract regions, among others. This overlap between 7 and 14 dpi was only partial: of the 64 regions significant at 7 dpi, 32 remained significant at 14 dpi, whereas 32 were restricted to 7 dpi and 12 additional regions were unique to 14 dpi (Figure 6B and Additional file 5). This temporal redistribution differed across anatomical compartments. In the isocortex, 13 regions were significant both at 7 and 14 dpi, whereas 20 were restricted to 7 dpi and seven emerged only at 14 dpi. In contrast, all five thalamic regions significant at 7 dpi remained significant at 14 dpi, with five additional thalamic regions becoming significant at the later time point, indicating progressive expansion of the thalamic response. Fiber tract changes showed a different pattern: nine regions were significant at both time points and seven were restricted to 7 dpi, with no additional fiber tracts becoming significant at 14 dpi. Thus, although the ipsilateral *Hexb* response remained anatomically widespread at 14 dpi, the regions contributing to this response changed substantially over time, with partial redistribution of the cortical response, expansion of the thalamic involvement and contraction of the fiber tract response.

Having established the spatial distribution of injury-associated *Hexb* changes relative to control, we next examined the temporal evolution of the response by directly comparing post-pMCAO time points (Figure 6C). Between 1 and 7 dpi, *Hexb* intensity increased in 63 regions and decreased only in the main olfactory bulb (MOB; −28.9%). Between 1 and 14 dpi, 52 regions showed increased intensity. The most extensive changes occurred in the isocortex. Between 1 and 7 dpi, *Hexb* intensity increased in 25 isocortical regions, predominantly within somatosensory, motor and auditory areas. The largest increases occurred in the primary somatosensory area, unassigned, layer 6a (SSp-un6a; +1,096.7%), primary somatosensory area, upper limb, layer 6a (SSp-ul6a; +667.8%), dorsal auditory area, layer 6a (AUDd6a; +579.3%) and primary motor area, layer 6a (MOp6a; +522.8%) (Figure 6C). Twelve isocortical regions remained significantly higher at 14 than at 1 dpi, including somatosensory, motor and visual areas. However, no isocortical region changed significantly between 7 and 14 dpi, indicating that the cortical *Hexb* response was largely maintained after 7 dpi rather than undergoing widespread resolution.

A delayed and progressively expanding response was evident in the thalamus, whereas changes in fiber tracts were already widespread by 7 dpi. Between 1 and 7 dpi, *Hexb* intensity increased in 10 thalamic regions, including the VPM (+250.3%), ventral posterolateral nucleus of the thalamus (VPL; +216.0%), posterior complex of the thalamus (PO; +119.2%), and VPLpc (+87.4%) (Figure 6C and Figure 7A-E). Twenty-one fiber tracts also showed increased intensity, with the largest relative increases in the df (+355.4%), pyd (+287.4%), scwm (+250.2%), py (+242.2%), and cst (+194.2%) (Figures 6C and 7H-N). At 14 dpi, *Hexb* intensity remained significantly higher than at 1 dpi in 13 thalamic and 13 fiber tract regions. Particularly large increases were detected in VPM (+545.2%), VPL (+461.0%), VPLpc (+432.8%), pyd (+202.7%), cst (+142.5%), and scwm (+97.7%) (Figures 6C and 7B-D, K-M).

**Figure 7.**
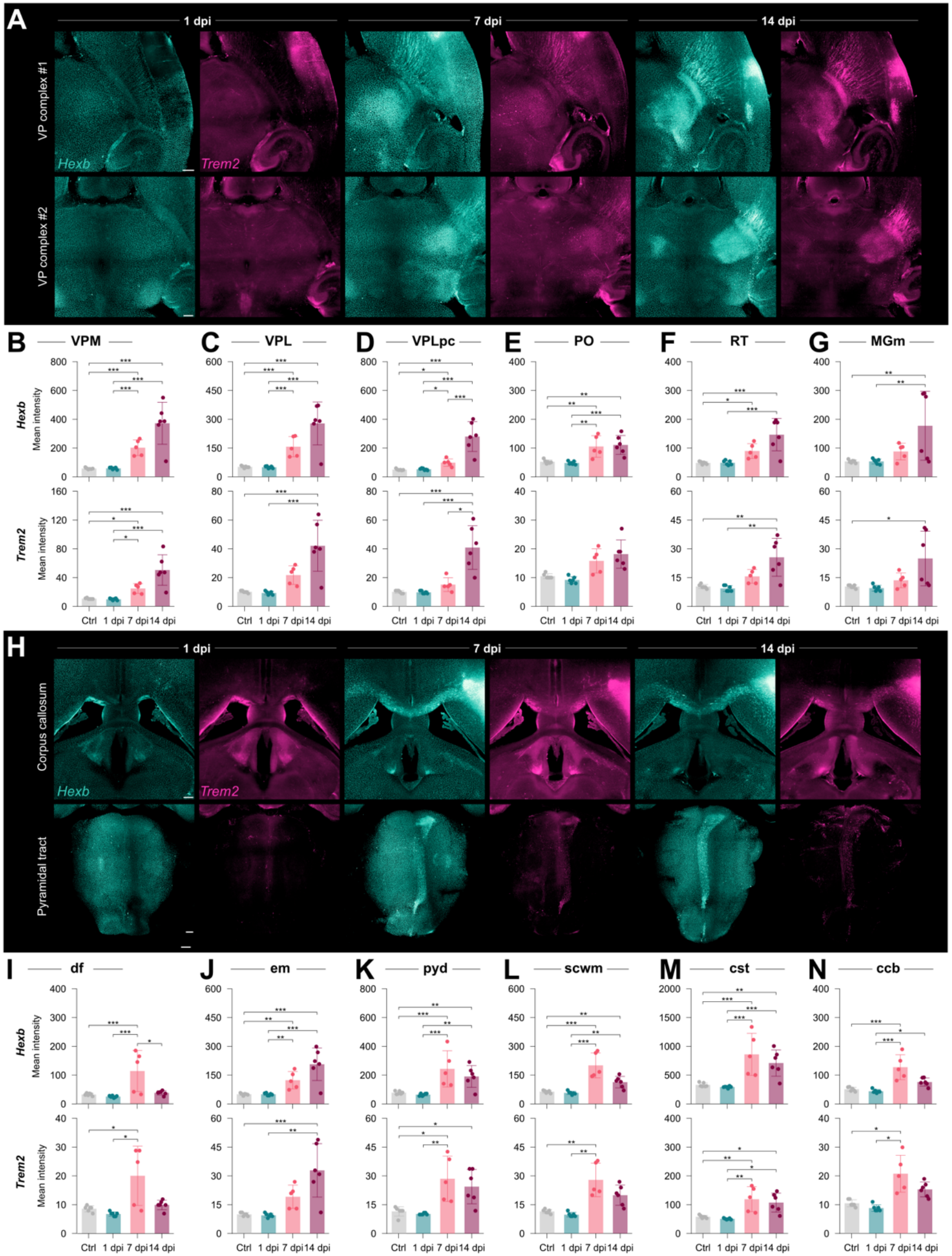
*Hexb* and *Trem2* expression in the ventral posterior thalamus and selected fiber tracts. **(A)** Representative horizontal projections of *Hexb* (cyan) and *Trem2* (magenta) in the VP complex at 1, 7 and 14 dpi at two dorsoventral levels (#1: 200 µm; #2: 300 µm). **(B–G)** Ipsilateral *Hexb* (upper) and *Trem2* (lower) mean intensity in the VPM **(B)**, VPL **(C)**, VPLpc **(D)**, PO **(E)**, RT **(F)**, and MGm **(G)**. **(H)** Representative horizontal projections of *Hexb* and *Trem2* in the corpus callosum (100 µm) and pyramidal tract (800 µm) at 1, 7 and 14 dpi. **(I-N)** Ipsilateral *Hexb* (upper) and *Trem2* (lower) mean intensity in the df **(I)**, em **(J)**, pyd **(K)**, scwm **(L)**, cst **(M)**, and ccb **(N)**. Scale bars, 300 µm. Data are presented as mean ± SEM, and dots represent individual animals. Comparisons are indicated in the bar charts; p-values were corrected using FDR: p ≤ 0.05 (*), p ≤ 0.01 (**), p ≤ 0.001 (***). Abbreviations: ccb, corpus callosum, body; cst, corticospinal tract; Ctrl, control; df, dorsal fornix; dpi, days post-infarction; em, external medullary lamina of the thalamus; MGm, medial geniculate complex, medial part; PO, posterior complex of the thalamus; pyd, pyramidal decussation; RT, reticular nucleus of the thalamus; scwm, supra-callosal cerebral white matter; VPL, ventral posterolateral nucleus of the thalamus; VPLpc, ventral posterolateral nucleus of the thalamus, parvicellular part; VPM, ventral posteromedial nucleus of the thalamus.

Despite the substantial redistribution of regions significant relative to control between 7 and 14 dpi, direct comparison of these time points identified only two significant changes. *Hexb* intensity increased further in the VPLpc (+184.3%), whereas df decreased by 66.7% (Figures 6C and 7D, I). Thus, the changing anatomical pattern of significance relative to control was not accompanied by widespread changes in *Hexb* intensity between 7 and 14 dpi. Instead, the thalamic response showed selective progression in VPLpc, while the fiber tract response showed selective resolution in df.

The overlap between time points indicated predominantly persistent responses, with limited progression or resolution after 7 dpi. All five thalamic regions that were significantly increased relative to control at 7 dpi also remained significant at 14 dpi, while five additional thalamic regions reached significance at 14 dpi (Additional file 5). Of the 16 fiber tracts significantly increased at 7 dpi, nine remained significant at 14 dpi, seven were restricted to 7 dpi and none was unique to 14 dpi. Nevertheless, direct comparison of 7 and 14 dpi identified only two significant changes: *Hexb* intensity increased further in VPLpc (+184.3%) and decreased in df (−66.7%) (Figure 6C). Thus, the thalamic response showed selective progression in VPLpc, whereas the fiber-tract response was generally maintained but showed selective resolution in df.

Collectively, these findings demonstrate a delayed and anatomically widespread increase in ipsilateral *Hexb* intensity following pMCAO. The response increased markedly between 1 and 7 dpi, was particularly prominent in sensorimotor cortex, somatosensory thalamic nuclei and major fiber tracts, and subsequently showed substantial regional redistribution relative to control but relatively few direct changes between 7 and 14 dpi. This profile differs from that of IBA1 intensity, which declined extensively between 7 and 14 dpi, suggesting that the two markers identify overlapping anatomical responses but distinct temporal phases of the ipsilateral myeloid response.

Contralateral changes in *Hexb* intensity were considerably more limited than ipsilateral changes. At 1 dpi, *Hexb* intensity was reduced relative to control in the retrosplenial area, dorsal part, layer 1 (RSPd1), and the arcuate hypothalamic nucleus (ARH) (Additional file 6). By 7 dpi, a different pattern emerged, with significantly increased *Hexb* intensity relative to control in the primary motor area, layer 6b (MOp6b), primary somatosensory area, upper limb, layer 6b (SSp-ul6b), df, and ccb. No contralateral regions differed significantly from control at 14 dpi. Thus, contralateral changes were transient, comprising an early reduction in selected regions followed by a limited cortical and fiber tract response at 7 dpi.

Comparison between time points further supported this temporal pattern. Between 1 and 7 dpi, *Hexb* intensity increased in six regions: MOp6b (+95.1%), SSp-ul6b (+85.0%), ARH (+79.8%), df (+374.9%), pyd (+141.3%), and ccb (+104.1%) (Additional file 6). Five of these regions also increased ipsilaterally, whereas ARH did not. The increase in ARH reflected recovery from its reduction at 1 dpi rather than an elevation above control. Consistent with this, ARH also increased between 1 and 14 dpi (+105.2%) but no longer differed from control at 14 dpi. No significant contralateral changes were detected between 7 and 14 dpi. Overall, the contralateral response was markedly more restricted than the ipsilateral response, with a transient cortical and fiber tract component at 7 dpi, whereas the thalamic response remained exclusively ipsilateral.

### Restricted sub-acute Trem2 response in Hexb^+^ regions

To determine whether the changes in *Hexb* signal were accompanied by an injury-associated transcriptional response, we quantified *Trem2* mean intensity within the *Hexb*^+^ segmentation mask (Figure 6A, B). At 1 dpi, no ipsilateral regions showed significant changes in *Trem2* intensity relative to control (Additional file 5). By 7 dpi, *Trem2* intensity was significantly increased in 25 regions, predominantly in the isocortex (17 regions) and fiber tracts (seven regions), while VPM was the only thalamic region significantly increased at this time point (Figure 6D and Additional file 5). At 14 dpi, 22 regions showed significantly increased *Trem2* intensity relative to control, including 10 isocortical, five thalamic and 5 fiber tract regions, together with globus pallidus, external segment (GPe) and globus pallidus, internal segment (GPi).

We next examined the temporal evolution of the response by directly comparing post-pMCAO time points (Figure 6D). Between 1 and 7 dpi, *Trem2* intensity increased significantly in 23 ipsilateral regions, with no significant decreases. These changes were concentrated in the isocortex (12 regions) and fiber tract regions (seven regions). The largest cortical increases occurred in SSp-un6a (+818.0%), SSp-ul6a (+466.6%) and AUDd6a (+414.0%), while cst increased by 135.3%. VPM was the only thalamic region showing a significant increase during this interval (+154.5%). Between 1 and 14 dpi, *Trem2* intensity was significantly increased in 14 regions, including four isocortical, four thalamic and four fiber tract regions, together with GPe and GPi in the pallidum. In contrast, direct comparison of 7 and 14 dpi identified only a single significant change, with *Trem2* intensity increasing further in VPLpc from 15.2 to 41.0 (+169.7%). Thus, much of the *Trem2* response was established by 7 dpi, while the thalamic response showed selective further progression in VPLpc (Figures 6D and 7).

All regions showing significant *Trem2* changes were also significant in the corresponding *Hexb* analysis, whereas the *Hexb* response was considerably broader: 64 versus 23 regions between 1 and 7 dpi, 52 versus 14 regions between 1 and 14 dpi, and 44 versus 22 regions at 14 dpi relative to control (Figure 6C, D; Additional file 5). Thus, *Trem2* did not reveal a separate anatomical response but identified a more restricted subset of the *Hexb^+^* regions. These findings particularly point to delayed injury-associated microglial responses in somatosensory and motor cortical circuits, descending fiber tracts, followed by broader involvement of somatosensory thalamic relay nuclei at later stages.

### Whole-brain imaging identifies widespread microglia-associated transcript expression in the EAE model

To demonstrate the broader applicability of the whole-brain imaging pipeline beyond the pMCAO model, we applied the workflow to the EAE mouse model (Figure 8). Brains from EAE and naïve mice (n = 2 per group) were collected 18 days post-induction and processed using the same whole-brain ISH, tissue clearing, and light-sheet imaging approach used for the stroke experiment, enabling simultaneous visualization of the microglia-associated transcripts *Hexb* and *Trem2*, together with the oligodendrocyte marker *Mbp* (Figure 8A). Representative horizontal sections demonstrated widespread alterations in microglia-associated transcript distribution throughout the EAE brain compared with naïve controls (Figure 8B). Increased *Hexb* and *Trem2* signal was observed across multiple neuroanatomical regions, including the cerebellum, medulla, and hypothalamus, consistent with the diffuse neuroinflammatory pathology characteristic of EAE. In parallel, *Mbp* staining illustrated the extensive white matter architecture and revealed regional differences in myelin-associated signal within affected areas (Figure 8B).

**Figure 8.**
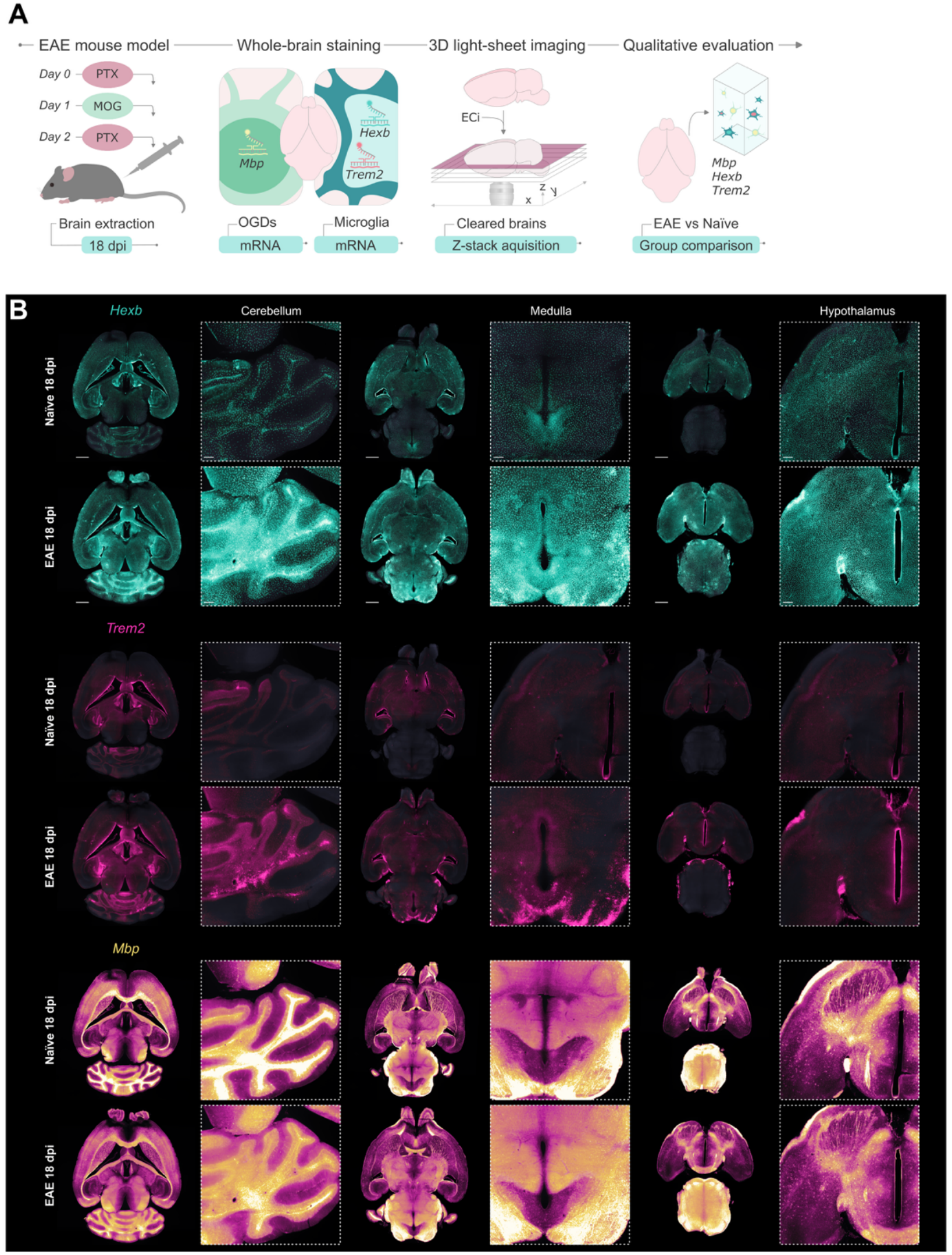
Whole-brain *Hexb*, *Trem2* and *Mbp* expression in the EAE mouse model. (**A**) Experimental workflow. Brains from EAE and naïve mice (n = 2 per group) were collected 18 days after immunization and processed for whole-brain ISH to detect the microglial transcripts *Hexb* and *Trem2* and the oligodendrocyte transcript *Mbp*, followed by tissue clearing and LSFM. (**B**) Representative horizontal sections (50 µm projections) showing *Hexb*, *Trem2* and *Mbp* (top to bottom) at the level of the cerebellum, medulla and hypothalamus (left to right) in naïve and EAE mice, with *Mbp* displayed using a perceptually uniform colour scale. Full sections (scale bars, 1000 µm) and magnified views (scale bars, 200 µm) are shown. Abbreviations: EAE, experimental autoimmune encephalomyelitis; ISH, *in situ* hybridization; LSFM, light-sheet fluorescence microscopy. dpi, days post-immunization (in this figure only); MOG, myelin oligodendrocyte glycoprotein; OGDs, oligodendrocytes; PTX, pertussis toxin.

Together, these data demonstrate that the imaging workflow is applicable to both focal and disseminated neuroinflammatory disease models and enables simultaneous whole-brain visualization of microglial and oligodendroglial markers within intact tissue.

## Discussion

Here, we established an integrated whole-brain imaging and analysis workflow to resolve the spatiotemporal organization of microglia-associated neuroinflammation following experimental ischemic stroke. The combination of tissue clearing and light-sheet fluorescence microscopy with whole-brain protein and mRNA detection, atlas registration, and AI-assisted image analysis revealed three principal features of the response. First, IBA1, *Hexb*, and *Trem2* displayed a pronounced distance-dependent peri-infarct response, with the strongest changes close to the lesion during the subacute phase. Second, microglia-associated changes extended beyond the ischemic territory into thalamic nuclei and fiber tracts, where distinct temporal trajectories emerged. Callosal regions showed a predominantly subacute response, whereas the ventral posterior (VP) thalamic complex displayed a progressive response extending to 14 dpi. Third, IBA1, *Hexb*, and *Trem2* showed overlapping but non-identical spatial and temporal patterns. Together, these findings support a model in which post-stroke neuroinflammation evolves across anatomically distinct brain compartments rather than representing a uniform response confined to the primary lesion.

Microglial accumulation and activation around ischemic lesions are well established [8, 9]. Our three-dimensional distance-based analysis extends this framework by resolving the peri-infarct response as a fine-grained gradient independent of anatomical region boundaries. IBA1 volume fraction and *Hexb* and *Trem2* mean intensities were highest close to the infarct and generally decreased with increasing distance, with the strongest responses during the subacute phase. This spatial organization is consistent with recent single-cell and spatial transcriptomic studies demonstrating marked regional heterogeneity of post-ischemic microglial responses [4, 6, 19]. Zucha et al., in particular, identified spatially distinct transcriptional environments across the ischemic lesion and surrounding tissue, with inflammation and cell death dominating the lesion core and intense cell-cell communication, including ApoE-*Trem2* signalling, at the lesion periphery [19]. The latter observation is consistent with the peri-infarct *Trem2* gradient observed here. Our findings complement these molecular observations by demonstrating that microglia-associated protein and transcript signals can be resolved as quantitative three-dimensional gradients extending from the infarct boundary. Rather than reflecting a binary distinction between injured and unaffected tissue, the peri-infarct response therefore appears spatially graded and strongly dependent on both distance from the lesion and time after injury.

Beyond the peri-infarct region, whole-brain mapping identified microglia-associated changes in structures remote from the primary cortical lesion. Secondary neurodegeneration following cortical stroke is well documented in anatomically connected regions and can involve anterograde and retrograde degeneration along affected pathways [10–14]. Our findings add a temporal dimension to this framework: remote inflammatory responses were not uniform but followed region-specific trajectories. Thus, the whole-brain inflammatory response does not appear to represent simply an outward expansion of peri-infarct inflammation, but rather the emergence of secondary responses shaped by anatomical context and time after the primary injury.

This was most evident in the ipsilateral VP thalamic complex. Increases in IBA1 intensity (VPM, VPLpc) were accompanied by progressive increases in *Hexb* and *Trem2*, with the strongest transcriptional responses at 14 dpi. The VP complex comprises major somatosensory relay nuclei connected to cortical territories affected by distal MCA occlusion, providing an anatomical basis for its susceptibility to secondary injury. Cao et al. demonstrated progressive microglial activation and secondary neurodegeneration in the ipsilateral thalamus after cortical stroke [10]. The same study further identified a CD11c^+^ microglial subtype with a disease-associated-like signature in the degenerating thalamus, and showed that microglial activation (from day 1) preceded neurodegeneration (from day 7), supporting the concept that remote degeneration is accompanied by a locally specialized microglial response [10].

Recent studies localize this delayed pathology more specifically to the ventroposterior thalamus. Following distal MCA occlusion in rats, Wu et al. demonstrated a spatiotemporal microglial response in the ipsilateral ventroposterior thalamus accompanied by delayed neuronal loss and gliosis, and P2X7 inhibition attenuated microglial activation, NLRP3/IL-1β signalling, and secondary tissue injury [47]. Of particular relevance to our findings, Peng et al. recently identified pronounced microglial C1q expression in the ipsilateral ventroposterior thalamus two weeks after distal MCA occlusion [48]. Microglia-derived C1q was linked to endothelial VCAM-1 expression via CD93 and to BBB disruption, while microglia-targeted C1qa knockdown or C1q neutralization attenuated vascular dysfunction and secondary neuronal injury [48]. Although obtained in a different species, the anatomical localization and timing of these observations closely parallel the progressive *Hexb* and *Trem2* responses detected in the VP complex in our study. While our data do not establish the mechanisms driving this secondary response, this convergence supports the VP thalamus as a particularly vulnerable site of delayed microglia-associated pathology following cortical ischemia.

The contrasting temporal profiles of the peri-infarct and thalamic responses are noteworthy. Whereas the peri-infarct response was most pronounced during the subacute phase, the VP transcriptional response continued to increase at 14 dpi. Remote thalamic inflammation may therefore reflect biological processes distinct from those dominating the immediate peri-infarct environment, potentially associated with progressive secondary degeneration. However, our findings do not establish a direct causal relationship between cortical injury and the thalamic response, and pathway-specific tracing combined with markers of neuronal degeneration will be required to determine how loss of connectivity relates to the evolving inflammatory response.

A different temporal pattern emerged in fiber-tract regions. Callosal structures showed prominent subacute responses, with several measures peaking at 7 dpi, whereas *Hexb* and *Trem2* signals in more distal corticospinal tract-associated regions (cst, pyd) remained elevated at 14 dpi. Selected callosal responses were also bilateral despite the unilateral cortical infarct. These findings indicate that secondary microglia-associated responses extend across distributed white-matter pathways and evolve with region-specific kinetics.

This interpretation is supported by evidence that focal ischemic stroke can induce secondary white-matter pathology beyond the primary lesion. Liu et al. demonstrated bilateral white-matter hyperintensities in the corpus callosum and fornix four months after MCA occlusion in rats, accompanied by microglial and astrocytic activation in the bilateral corpus callosum [49]. These observations are consistent with the bilateral callosal changes, and the contralateral increases at 7 dpi observed here in IBA1 intensity in the df, scwm, ccb, and ccs and in *Hexb* intensity in the df and ccb, and they support the concept that unilateral cortical injury can generate inflammatory responses across distributed white-matter networks. The distinct timing of callosal and more distal tract-associated responses may reflect different stages of secondary axonal or myelin pathology. However, because we did not directly assess axonal degeneration, myelin integrity, or structural connectivity, these responses cannot be attributed specifically to Wallerian degeneration or demyelination. Combining whole-brain inflammatory mapping with tract tracing and direct measures of axonal and myelin pathology will be important for resolving the mechanisms underlying these spatially distributed responses.

A central feature of the present approach is the integration of complementary protein- and transcript-based readouts. IBA1 is widely used to visualize microglia and other CNS myeloid cells, but changes in IBA1 signal alone cannot distinguish alterations in cellular abundance, morphology, protein expression, or functional state. We therefore complemented IBA1 mapping with *Hexb*, a robust microglia-enriched transcript expressed across several physiological and pathological microglial states [21]. The delayed increases in *Hexb* within thalamic and fiber-tract regions provide complementary evidence for a microglia-associated transcriptional response at secondary sites identified independently by IBA1 mapping. Because *Hexb* expression is relatively stable across microglial states, increased regional *Hexb* intensity may primarily reflect increased local microglial density rather than per-cell transcriptional upregulation, although the latter cannot be excluded. However, because *Hexb* intensity was quantified within the *Hexb^+^* segmentation, changes in cell density and per-cell expression cannot be fully separated with the present readout.

Recent work has also expanded the biological context of *Hexb*, linking microglial β-hexosaminidase to lysosomal and ganglioside homeostasis [23]. Nevertheless, our measurements quantify regional *Hexb* mRNA and do not establish altered lysosomal activity or other specific cellular functions. We therefore interpret *Hexb* primarily as a microglia-enriched transcriptional readout in the present context rather than as a marker of a defined functional state.

*Trem2* showed a more restricted regional response than *Hexb* and distinct temporal profiles across thalamic and fiber-tract regions. TREM2 regulates multiple aspects of microglial biology, including survival, lipid handling, metabolism, and phagocytosis [25, 28], and has been implicated in the response to cerebral ischemia [27, 29]. Single-nucleus RNA sequencing after transient MCA occlusion in mice has identified an ischemia-enriched *Trem2*/*Igf1*-high microglial population with enhanced oxidative phosphorylation, and functional experiments supported a TREM2–IGF1 axis involved in microglial metabolic adaptation and neuroprotection after stroke [50]. TREM2 deficiency impairs microglial phagocytosis and exacerbates ischemic damage [27], and TREM2-dependent signalling has more recently been linked to microglial/macrophage phagocytosis after ischemic stroke through the TREM2-DAP10-PI3K pathway [51]. These studies provide mechanistic context for *Trem2* as an injury-responsive microglial gene after cerebral ischemia.

Importantly, however, increased *Trem2* expression in our study should not be equated with TREM2-dependent phagocytosis, neuroprotection, or a defined functional microglial state. Regional *Trem2* mRNA intensity cannot resolve the phenotype or function of individual expressing cells. This distinction is particularly important given the substantial spatial and temporal heterogeneity of post-ischemic myeloid populations revealed by single-cell and spatial transcriptomic studies [4, 6, 19]. The differing *Trem2* trajectories in callosal regions and the VP thalamus may therefore reflect distinct microenvironments or stages of secondary tissue injury rather than a common activation programme.

More broadly, the non-identical patterns of IBA1, *Hexb*, and *Trem2* emphasize the limitations of defining post-stroke microglial responses using a single marker. IBA1 changes were evident acutely in several regions, whereas ipsilateral increases *Hexb* and *Trem2* emerged only from the subacute phase, and *Hexb* generally identified more affected regions than *Trem2*. These readouts capture different aspects of the inflammatory response and should therefore be viewed as complementary rather than interchangeable. Their integration within the same anatomical framework provides a more nuanced representation of the evolving microglia-associated response while avoiding the assignment of specific cellular states based on individual markers.

Preserving anatomical context is a major advantage of the present workflow. Conventional histology provides high cellular and morphological resolution but generally samples selected sections or predefined regions, whereas single-cell transcriptomics provides extensive molecular information at the expense of native three-dimensional organization. Spatial transcriptomics retains anatomical information but is commonly restricted to selected sections or tissue volumes. Advances in tissue clearing and whole-organ molecular imaging are beginning to bridge these scales [15–19]. By integrating whole-brain protein and mRNA imaging with automated segmentation, atlas registration, and quantitative analysis, our workflow provides a complementary strategy for identifying spatially distributed inflammatory responses without requiring all regions of interest to be specified a priori.

This proved particularly valuable in the pMCAO model. An analysis restricted to the infarct and surrounding cortex would have captured the strong local response but not the distinct temporal trajectories in the VP thalamus, corpus callosum, and distal tract-associated regions within the same experimental framework. Whole-brain mapping can therefore function as a discovery platform for identifying anatomically defined secondary sites for subsequent cellular and mechanistic investigation. Rather than replacing high-resolution histology, single-cell sequencing, or spatial transcriptomics, the workflow complements these approaches by providing a three-dimensional anatomical framework in which local and remote inflammatory responses can be compared.

The application of the workflow to EAE further demonstrates its potential beyond focal ischemic injury. In contrast to the spatially structured response following pMCAO, EAE was associated with widespread alterations in *Hexb* and *Trem2* across multiple neuroanatomical regions, consistent with the disseminated nature of inflammatory and demyelinating pathology in this model. However, the EAE analysis included only two EAE and two naïve animals and was intended as a proof-of-principle demonstration. These data should therefore not be interpreted as a quantitative characterization of EAE pathology or specific microglial states.

Rather, they demonstrate that the whole-brain ISH and imaging framework can be transferred from a focal injury model to a model characterized by widespread neuroinflammation.

Several limitations warrant consideration. First, the pMCAO experiments were performed in male mice, and post-stroke immune responses may vary with sex, age, and systemic context [4, 6]. Second, although whole-brain imaging preserves spatial information, the present approach does not provide the transcriptomic resolution required to define individual microglial states. Changes in *Hexb* and *Trem2* should therefore be interpreted as regional microglia-associated transcriptional changes rather than evidence of specific functional phenotypes. Similarly, IBA1 is not exclusively expressed by resident microglia under pathological conditions, and IBA1-based imaging cannot fully distinguish resident microglia from infiltrating myeloid cells. In addition, IBA1 and *Hexb/Trem2* were assessed in separate cohorts processed with different fixatives, which precludes direct correlation of protein and transcript signals within the same animal.

Third, the analysis extends to 14 dpi and therefore captures the acute and subacute responses and the emergence of secondary pathology but not its longer-term evolution. Secondary thalamic degeneration and neuroinflammation can persist for weeks to months after cortical stroke [10, 47, 48]. Longer follow-up will be required to determine whether the VP *Hexb* and *Trem2* responses persist, resolve, or transition into chronic patterns. Fourth, the anatomical association between the cortical lesion and remote thalamic and fiber-tract responses does not establish connectivity or causality. Tract tracing, longitudinal imaging, and direct measures of neuronal, axonal, and myelin degeneration will be required to link these inflammatory responses to degeneration of specific pathways.

Finally, the present readouts provide quantitative regional information but do not resolve microglial morphology and molecular phenotype at single-cell resolution. Integrating whole-brain mapping with higher-resolution three-dimensional imaging, multiplexed molecular profiling, and single-cell or spatial transcriptomic approaches could link the anatomical patterns identified here to specific cellular states and mechanisms. The VP thalamus represents a particularly compelling target for such studies given the convergence between our whole-brain mapping and recent mechanistic evidence of delayed microglia-associated pathology in this region [47, 48].

## Conclusions

In conclusion, microglia-associated neuroinflammation after focal cortical ischemia is organized across space and time rather than confined to the primary ischemic territory. A pronounced distance-dependent peri-infarct response was accompanied by secondary changes in fiber tracts and thalamic nuclei with distinct temporal trajectories. In particular, the progressive response within the VP thalamic complex contrasted with the predominantly subacute response in callosal regions, highlighting the regional dynamics of secondary neuroinflammation. The accompanying *Hexb* and *Trem2* changes further demonstrate that these remote responses involve microglia-associated transcriptional alterations in addition to changes in IBA1 immunoreactivity. By integrating whole-brain protein and mRNA imaging while retaining three-dimensional anatomical context, our approach provides a framework for identifying when and where neuroinflammatory responses emerge across the CNS and for directing mechanistic investigation towards secondary sites of pathology.

## List of abbreviations

AI: artificial intelligence
BBB: blood–brain barrier
CC3D: connected-components-3D
ccb: corpus callosum body
ccs: corpus callosum splenium
CNS: central nervous system
cst: corticospinal tract
DCM: dichloromethane
df: dorsal fornix
DMSO: dimethyl sulfoxide
dpi: days post-infarction
DS: donkey serum
EAE: experimental autoimmune encephalomyelitis
ECi: ethyl cinnamate
FDR: false discovery rate
HCR: hybridization chain reaction
IACUC: Institutional Animal Care and Use Committee
IBA1: ionized calcium-binding adaptor molecule 1
iDISCO: immunolabelling-enabled three-dimensional imaging of solvent-cleared organs
IHC: immunohistochemistry
int: internal capsule
IoU: Intersection-over-Union
i.p.: intraperitoneal
ISH: *in situ* hybridization
LSFM: light-sheet fluorescence microscopy
MCA: middle cerebral artery
MeOH: methanol
MGm: medial geniculate complex, medial part
MOG: myelin oligodendrocyte glycoprotein
NBF: neutral buffered formalin
PBS: phosphate-buffered saline
PFA: paraformaldehyde
PLIP: Pathology Language-Image Pretraining
pMCAO: permanent middle cerebral artery occlusion
PO: posterior complex of the thalamus
PTwH: PBS with Tween-20 and heparin
PTx.2: PBS with 0.2% Triton X-100
pp: percentage points
py: pyramid
pyd: pyramidal decussation
RT: room temperature
s.c.: subcutaneous
scwm: supra-callosal cerebral white matter
SM22a: smooth muscle protein 22a (transgelin)
SSC: saline-sodium citrate
UMAP: Uniform Manifold Approximation and Projection
VF: volume fraction
VP: ventral posterior complex of the thalamus
VPL: ventral posterolateral nucleus of the thalamus
VPLpc: ventral posterolateral nucleus of the thalamus, parvicellular part
VPM: ventral posteromedial nucleus of the thalamus
VPMpc: ventral posteromedial nucleus of the thalamus, parvicellular part. Other brain region abbreviations follow the Allen Mouse Brain Atlas nomenclature and are defined at first use in the text.

## Declarations

### Ethics approval and consent to participate

Animal studies were conducted at the University of Southern Denmark and performed in accordance with guidelines and permits issued by the Danish Animal Experiments Inspectorate (protocol number 2023-15-0201-01603). Animal studies conducted at the University of Miami Miller School of Medicine, Florida, USA were performed in accordance with protocols and guidelines approved by the Institutional Animal Care and Use Committee (IACUC) of the University of Miami (protocol number 23-074). The use of human data is not applicable to this manuscript.

### Consent for publication

Not applicable.

### Availability of data and materials

Data sets and source code are available upon reasonable request.

### Authors’ contributions

Conceptualization: LLL, TT, JHS, UR, and KLL. Methodology: LLL, KS, TT. Investigation: animal work in the pMCAO model – LLL, LB, TW, KLL; animal work in the EAE model – BC, RB; staining and imaging – LLL. Formal analysis: KWA, LLL, KS, JP. Resources: KLL, RB, UR. Visualization: LLL, KS. Supervision: KLL, KS, UR, JHS. Writing – original draft: LLL, KS, UR, KLL. Writing – review and editing: LLL, KS, UR, and KLL. All authors read and approved the final manuscript.

## Acknowledgements

Special thanks to Neringa Zitkute for skilful technical support in the laboratory.

## Use of generative AI

During the preparation of this manuscript, the authors used Claude (Anthropic) to improve language, readability and consistency of the text, and to check formatting against the journal’s submission guidelines. The tool was not used to generate data, perform analyses, interpret results or produce references. All AI-assisted output was reviewed and edited by the authors, who take full responsibility for the content of the publication. This statement does not refer to the deep learning-based segmentation models described above, which are part of the analysis pipeline.

## Additional files

**Additional file 1. Contralateral IBA1 heatmaps and ipsilateral IBA1 intensity changes at three post-stroke timepoints.** (**A**) Heatmaps of contralateral IBA1 volume fraction (%, left) and mean intensity (arbitrary units, right) in control mice and at 1, 7 and 14 dpi. Columns represent individual brain regions ordered by metaregion. (**B**) Manhattan-style plots of the change in ipsilateral IBA1 mean intensity relative to control at 1, 7 and 14 dpi, expressed as log2 fold change (only increases are shown). Regions with significant changes (FDR-corrected p ≤ 0.05) are shown in metaregion colours and non-significant regions in grey; boxes list the regions with the largest significant increases within each metaregion. Regions within the infarct core were excluded. Abbreviations: CB, cerebellum; HB, hindbrain; HPF, hippocampal formation; HY, hypothalamus; MB, midbrain; OLF, olfactory areas; PAL, pallidum; sp, cortical subplate; STR, striatum; TH, thalamus; Ctrl, control; dpi, days post-infarction. Other brain region abbreviations follow the Allen Mouse Brain Atlas nomenclature.

**Additional file 2. Overlap and direction of region-wise IBA1 changes within major brain divisions. (A, B)** Venn diagrams of ipsilateral isocortical, thalamic and fiber tract regions with significant increases relative to control at 1, 7 and 14 dpi for IBA1 volume fraction **(A)** and mean intensity **(B)**. **(C)** Matrix plots of significant changes in ipsilateral IBA1 volume fraction for the ten isocortical regions for each group comparison with the largest changes relative to control, the ten isocortical regions for each group comparison with the largest temporal changes, and all significant thalamic and fiber tract regions. Rows represent brain regions and columns represent group comparisons. Coloured squares indicate significant differences (FDR-corrected p ≤ 0.05), with colour intensity showing the log2 fold change; red indicates higher and blue lower values in the first group of the comparison (e.g., 7 dpi in “7 dpi vs 1 dpi”); white indicates no significant difference. Abbreviations: Ctrl, control; dpi, days post-infarction; VF, volume fraction. Other brain region abbreviations follow the Allen Mouse Brain Atlas nomenclature.

**Additional file 3. IBA1 responses in selected thalamic regions at three post-stroke timepoints.** IBA1 volume fraction and mean intensity in the VPLpc **(A)**, VPM **(B)**, VPMpc **(C)**, PO **(D)**, LD **(E)**, and LGd-co **(F)**. For each region, representative coronal sections of group-average IBA1 volume fraction maps are shown at 1, 7 and 14 dpi with the region outlined. Bar plots show contralateral and ipsilateral volume fraction and mean intensity. Scale bars, 1000 µm. Data are presented as mean ± SEM, and dots represent individual animals. Comparisons are indicated in the bar charts; p-values were corrected using FDR: p ≤ 0.05 (*), p ≤ 0.01 (**), p ≤ 0.001 (***). Abbreviations: Contra, contralateral; Ctrl, control; dpi, days post-infarction; Ipsi, ipsilateral; LD, lateral dorsal nucleus of the thalamus; LGd-co, dorsal part of the lateral geniculate complex, core; PO, posterior complex of the thalamus; VF, volume fraction; VPLpc, ventral posterolateral nucleus of the thalamus, parvicellular part; VPM, ventral posteromedial nucleus of the thalamus; VPMpc, ventral posteromedial nucleus of the thalamus, parvicellular part.

**Additional file 4. IBA1 responses in selected fiber tract regions at three post-stroke timepoints.** IBA1 volume fraction and mean intensity in the df **(A)**, scwm **(B)**, ccb **(C)**, ccs **(D)**, pyd **(E)**, and cst **(F)**. For each region, representative coronal sections of group-average IBA1 volume fraction maps are shown at 1, 7 and 14 dpi with the region outlined. Bar plots show contralateral and ipsilateral volume fraction and mean intensity. Scale bars, 1000 µm. Data are presented as mean ± SEM, and dots represent individual animals. Comparisons are indicated in the bar charts; p-values were corrected using the false discovery rate (FDR): p ≤ 0.05 (*), p ≤ 0.01 (**), p ≤ 0.001 (***). Abbreviations: ccb, corpus callosum, body; ccs, corpus callosum, splenium; Contra, contralateral; cst, corticospinal tract; Ctrl, control; dpi, days post-infarction; df, dorsal fornix; Ipsi, ipsilateral; pyd, pyramidal decussation; scwm, supra-callosal cerebral white matter; VF, volume fraction.

**Additional file 5. Overlap of significant *Hexb* and *Trem2* changes between post-stroke timepoints.** Venn diagrams of ipsilateral brain regions with significant increases in *Hexb* (upper) and *Trem2* (lower) mean intensity relative to control at 1, 7 and 14 dpi, shown for all regions and separately for the isocortex, thalamus and fiber tracts. Significance was defined as FDR-corrected p ≤ 0.05. Abbreviations: dpi, days post-infarction.

**Additional file 6. *Hexb* and *Trem2* responses in df, ccb, and pyd at three post-stroke timepoints.** Contralateral *Hexb* (upper) and *Trem2* (lower) mean intensity in the df **(A)**, ccb **(B)**, and pyd **(C)**. Data are presented as mean ± SEM, and dots represent individual animals. Comparisons are indicated in the bar charts; p-values were corrected using FDR: p ≤ 0.05 (*), p ≤ 0.01 (**), p ≤ 0.001 (***). **(D)** Matrix plots of significant changes in contralateral *Hexb* mean intensity for all regions relative to control and over time. Rows represent brain regions and columns represent group comparisons. Coloured squares indicate significant differences (FDR-corrected p ≤ 0.05), with colour intensity showing the log2 fold change; red indicates higher and blue lower values in the first group of the comparison (e.g., 7 dpi in “7 dpi vs 1 dpi”); white indicates no significant difference. Regions within the infarct core were excluded. Abbreviations: ARH, arcuate hypothalamic nucleus; ccb, corpus callosum, body; Ctrl, control; df, dorsal fornix; dpi, days post-infarction; MOp6b, primary motor area, layer 6b; pyd, pyramidal decussation; RSPd1, retrosplenial area, dorsal part, layer 1; SSp-ul6b, primary somatosensory area, upper limb, layer 6b.

## References

1. Prinz M, Masuda T, Wheeler MA, Quintana FJ: Microglia and Central Nervous System-Associated Macrophages-From Origin to Disease Modulation. Annu Rev Immunol 2021, 39:251–277.

2. Li Q, Barres BA: Microglia and macrophages in brain homeostasis and disease. Nat Rev Immunol 2018, 18:225–242.

3. Hammond TR, Dufort C, Dissing-Olesen L, Giera S, Young A, Wysoker A, Walker AJ, Gergits F, Segel M, Nemesh J, et al: Single-Cell RNA Sequencing of Microglia throughout the Mouse Lifespan and in the Injured Brain Reveals Complex Cell-State Changes. Immunity 2019, 50:253–271 e256.

4. Del Aguila A, Zhang R, Yu X, Dang L, Xu F, Zhang J, Jain V, Tian J, Zhong XP, Sheng H, Yang W: Microglial heterogeneity in the ischemic stroke mouse brain of both sexes. Genome Med 2024, 16:95.

5. Masuda T, Sankowski R, Staszewski O, Prinz M: Microglia Heterogeneity in the Single-Cell Era. Cell Rep 2020, 30:1271–1281.

6. Garcia-Bonilla L, Shahanoor Z, Sciortino R, Nazarzoda O, Racchumi G, Iadecola C, Anrather J: Analysis of brain and blood single-cell transcriptomics in acute and subacute phases after experimental stroke. Nat Immunol 2024, 25:357–370.

7. Fumagalli L, Nazlie Mohebiany A, Premereur J, Polanco Miquel P, Bijnens B, Van de Walle P, Fattorelli N, Mancuso R: Microglia heterogeneity, modeling and cell-state annotation in development and neurodegeneration. Nat Neurosci 2025, 28:1381–1392.

8. Lambertsen KL, Finsen B, Clausen BH: Post-stroke inflammation-target or tool for therapy? Acta Neuropathol 2018.

9. Raffaele S, Fumagalli M: Dynamics of Microglia Activation in the Ischemic Brain: Implications for Myelin Repair and Functional Recovery. Front Cell Neurosci 2022, 16:950819.

10. Cao Z, Harvey SS, Chiang T, Foltz AG, Lee AG, Cheng MY, Steinberg GK: Unique Subtype of Microglia in Degenerative Thalamus After Cortical Stroke. Stroke 2021, 52:687–698.

11. Syeda W, Ermine CM, Khilf MS, Wright D, Brait VH, Nithianantharajah J, Kolbe S, Johnston LA, Thompson LH, Brodtmann A: Long-term structural brain changes in adult rats after mild ischaemic stroke. Brain Commun 2022, 4:fcac185.

12. Brunelli S, Giannella E, Bizzaglia M, De Angelis D, Sancesario GM: Secondary neurodegeneration following Stroke: what can blood biomarkers tell us? Front Neurol 2023, 14:1198216.

13. Zhang J, Zhang Y, Xing S, Liang Z, Zeng J: Secondary neurodegeneration in remote regions after focal cerebral infarction: a new target for stroke management? Stroke 2012, 43:1700–1705.

14. Shichita T, Ooboshi H, Yoshimura A: Neuroimmune mechanisms and therapies mediating post-ischaemic brain injury and repair. Nat Rev Neurosci 2023, 24:299–312.

15. Renier N, Wu Z, Simon DJ, Yang J, Ariel P, Tessier-Lavigne M: iDISCO: a simple, rapid method to immunolabel large tissue samples for volume imaging. Cell 2014, 159:896–910.

16. Murakami TC, Heintz N: Multiplexed and scalable cellular phenotyping toward the standardized three-dimensional human neuroanatomy. bioRxiv; 2024.

17. Kanatani S, Kreutzmann JC, Li Y, West Z, Larsen LL, Nikou DV, Eidhof I, Walton A, Zhang S, Rodriguez-Kirby LR, et al: Whole-brain spatial transcriptional analysis at cellular resolution. Science 2024, 386:907–915.

18. Ueda HR, Erturk A, Chung K, Gradinaru V, Chedotal A, Tomancak P, Keller PJ: Tissue clearing and its applications in neuroscience. Nat Rev Neurosci 2020, 21:61–79.

19. Zucha D, Abaffy P, Kirdajova D, Jirak D, Kubista M, Anderova M, Valihrach L: Spatiotemporal transcriptomic map of glial cell response in a mouse model of acute brain ischemia. Proc Natl Acad Sci U S A 2024, 121:e2404203121.

20. Imai Y, Ibata I, Ito D, Ohsawa K, Kohsaka S: A novel gene iba1 in the major histocompatibility complex class III region encoding an EF hand protein expressed in a monocytic lineage. Biochem Biophys Res Commun 1996, 224:855–862.

21. Masuda T, Amann L, Sankowski R, Staszewski O, Lenz M, P DE, Snaidero N, Costa Jordao MJ, Bottcher C, Kierdorf K, et al: Novel Hexb-based tools for studying microglia in the CNS. Nat Immunol 2020, 21:802–815.

22. Jia M, Zhang W, Zhu J, Huang C, Zhou J, Lian J, Wang Y, Teng H, Huang Z: Microglia-Specific Expression of HEXA and HEXB Leads to Poor Prognosis in Glioblastoma Patients. Front Oncol 2021, 11:685893.

23. Frosch M, Shimizu T, Wogram E, Amann L, Gruber L, Groisman AI, Fliegauf M, Schwabenland M, Chhatbar C, Zechel S, et al: Microglia-neuron crosstalk through Hex-GM2-MGL2 maintains brain homeostasis. Nature 2025, 646:913–924.

24. Huang T, Xiao Y, Zhang Y, Ge Y, Gao J: Combination of single-nucleus and bulk RNA-seq reveals the molecular mechanism of thalamus haemorrhage-induced central poststroke pain. Front Immunol 2023, 14:1174008.

25. Keren-Shaul H, Spinrad A, Weiner A, Matcovitch-Natan O, Dvir-Szternfeld R, Ulland TK, David E, Baruch K, Lara-Astaiso D, Toth B, et al: A Unique Microglia Type Associated with Restricting Development of Alzheimer’s Disease. Cell 2017, 169:1276–1290 e1217.

26. Krasemann S, Madore C, Cialic R, Baufeld C, Calcagno N, El Fatimy R, Beckers L, O’Loughlin E, Xu Y, Fanek Z, et al: The TREM2-APOE Pathway Drives the Transcriptional Phenotype of Dysfunctional Microglia in Neurodegenerative Diseases. Immunity 2017, 47:566–581 e569.

27. Kawabori M, Kacimi R, Kauppinen T, Calosing C, Kim JY, Hsieh CL, Nakamura MC, Yenari MA: Triggering receptor expressed on myeloid cells 2 (TREM2) deficiency attenuates phagocytic activities of microglia and exacerbates ischemic damage in experimental stroke. J Neurosci 2015, 35:3384–3396.

28. Filipello F, You SF, Mirfakhar FS, Mahali S, Bollman B, Acquarone M, Korvatska O, Marsh JA, Sivaraman A, Martinez R, et al: Defects in lysosomal function and lipid metabolism in human microglia harboring a TREM2 loss of function mutation. Acta Neuropathol 2023.

29. Wang H, Li X, Wang Q, Ma J, Gao X, Wang M: TREM2, microglial and ischemic stroke. J Neuroimmunol 2023, 381:578108.

30. Gao H, Di J, Clausen BH, Wang N, Zhu X, Zhao T, Chang Y, Pang M, Yang Y, He R, et al: Distinct myeloid population phenotypes dependent on TREM2 expression levels shape the pathology of traumatic versus demyelinating CNS disorders. Cell Rep 2023, 42:112773.

31. Raffaele S, Mannella FC, Thougaard E, Nielsen PV, Blickfeldt-Eckhardt M, Tolosa E, Munsterberg J, Magnus T, Mikkelsen JD, Gelderblom M, et al: TNFR2 signaling shapes the sex-specific remyelinating properties of microglia after experimental stroke. Neurotherapeutics 2025:e00745.

32. Clausen B, Degn M, Martin N, Couch Y, Karimi L, Ormhoj M, Mortensen ML, Gredal H, Gardiner C, Sargent, II, et al: Systemically administered anti-TNF therapy ameliorates functional outcomes after focal cerebral ischemia. J Neuroinflammation 2014, 11:203.

33. Gregersen R, Lambertsen K, Finsen B: Microglia and macrophages are the major source of tumor necrosis factor in permanent middle cerebral artery occlusion in mice. J Cereb Blood Flow Metab 2000, 20:53–65.

34. Madsen PM, Motti D, Karmally S, Szymkowski DE, Lambertsen KL, Bethea JR, Brambilla R: Oligodendroglial TNFR2 Mediates Membrane TNF-Dependent Repair in Experimental Autoimmune Encephalomyelitis by Promoting Oligodendrocyte Differentiation and Remyelination. J Neurosci 2016, 36:5128–5143.

35. Madsen PM, Desu HL, de Rivero Vaccari JP, Florimon Y, Ellman DG, Keane RW, Clausen BH, Lambertsen KL, Brambilla R: Oligodendrocytes modulate the immune-inflammatory response in EAE via TNFR2 signaling. Brain Behav Immun 2020, 84:132–146.

36. Desu HL, Illiano P, Choi JS, Ascona MC, Gao H, Lee JK, Brambilla R: TNFR2 Signaling Regulates the Immunomodulatory Function of Oligodendrocyte Precursor Cells. Cells 2021, 10.

37. Huang Z, Bianchi F, Yuksekgonul M, Montine TJ, Zou J: A visual-language foundation model for pathology image analysis using medical Twitter. Nat Med 2023, 29:2307–2316.

38. cleanlab: CleanVision. GitHub.

39. McInnes L, Healy J, Melville J: UMAP: Uniform Manifold Approximation and Projection for Dimension Reduction. arXiv 2018.

40. Arzt M, Deschamps J, Schmied C, Pietzsch T, Schmidt D, Tomancak P, R. H, Jug F: LABKIT: Labeling and Segmentation Toolkit for Big Image Data. Front Comput Sci 2022, 4:777728.

41. Solovyev R, Kalinin AA, Gabruseva T: 3D convolutional neural networks for stalled brain capillary detection. Comput Biol Med 2022, 141:105089.

42. Perens J, Salinas CG, Roostalu U, Skytte JL, Gundlach C, Hecksher-Sorensen J, Dahl AB, Dyrby TB: Multimodal 3D Mouse Brain Atlas Framework with the Skull-Derived Coordinate System. Neuroinformatics 2023, 21:269–286.

43. Perens J, Salinas CG, Skytte JL, Roostalu U, Dahl AB, Dyrby TB, Wichern F, Barkholt P, Vrang N, Jelsing J, Hecksher-Sorensen J: An Optimized Mouse Brain Atlas for Automated Mapping and Quantification of Neuronal Activity Using iDISCO+ and Light Sheet Fluorescence Microscopy. Neuroinformatics 2021, 19:433–446.

44. Klein S, Staring M, Murphy K, Viergever MA, Pluim JP: elastix: a toolbox for intensity-based medical image registration. IEEE Trans Med Imaging 2010, 29:196–205.

45. Wang Q, Ding SL, Li Y, Royall J, Feng D, Lesnar P, Graddis N, Naeemi M, Facer B, Ho A, et al: The Allen Mouse Brain Common Coordinate Framework: A 3D Reference Atlas. Cell 2020, 181:936–953 e920.

46. Tustison NJ, Cook PA, Holbrook AJ, Johnson HJ, Muschelli J, Devenyi GA, Duda JT, Das SR, Cullen NC, Gillen DL, et al: The ANTsX ecosystem for quantitative biological and medical imaging. Sci Rep 2021, 11:9068.

47. Wu X, Gong M, Peng L, Chen C, Hu Z, Sun W, Zuo X: P2X7 Receptor Inhibition Mitigates Microglial Activation, Neuroinflammation, and Secondary Thalamic Damage After Ischemic Stroke. Mol Neurobiol 2026, 63:401.

48. Peng L, Chen M, Zuo X, Wu X, Gong M, Qin Z, Sun W, Xu E: Targeting microglial C1q alleviates blood-brain barrier disruption in the thalamus after cortical infarction. J Neuroinflammation 2026, 23.

49. Liu R, Berry R, Wang L, Chaudhari K, Winters A, Sun Y, Caballero C, Ampofo H, Shi Y, Thata B, et al: Experimental Ischemic Stroke Induces Secondary Bihemispheric White Matter Degeneration and Long-Term Cognitive Impairment. Transl Stroke Res 2025, 16:645–654.

50. Yang S, Qin C, Chen M, Chu YH, Tang Y, Zhou LQ, Zhang H, Dong MH, Pang XW, Chen L, et al: TREM2-IGF1 Mediated Glucometabolic Enhancement Underlies Microglial Neuroprotective Properties During Ischemic Stroke. Adv Sci (Weinh) 2024, 11:e2305614.

51. Li X, Ding H, Qian S, Hou Z, Yang G, Ma Y, Gao Y, Zhang Y, Li T: cGAMP Enhances Microglial/Macrophage Phagocytosis in Ischemic Stroke Via Activation of the TREM2-DAP10-PI3K Pathway. Inflammation 2026, 49:28

