## Additional files for "Whole-brain spatiotemporal mapping of microglia-associated neuroinflammation": Additional files.pdf

[#]Now at Vibraint ApS.

*Corresponding authors: Lea Lydolph Larsen: lll@gubra.dk and Kate Lykke Lambertsen: klambertsen@health.sdu.dk

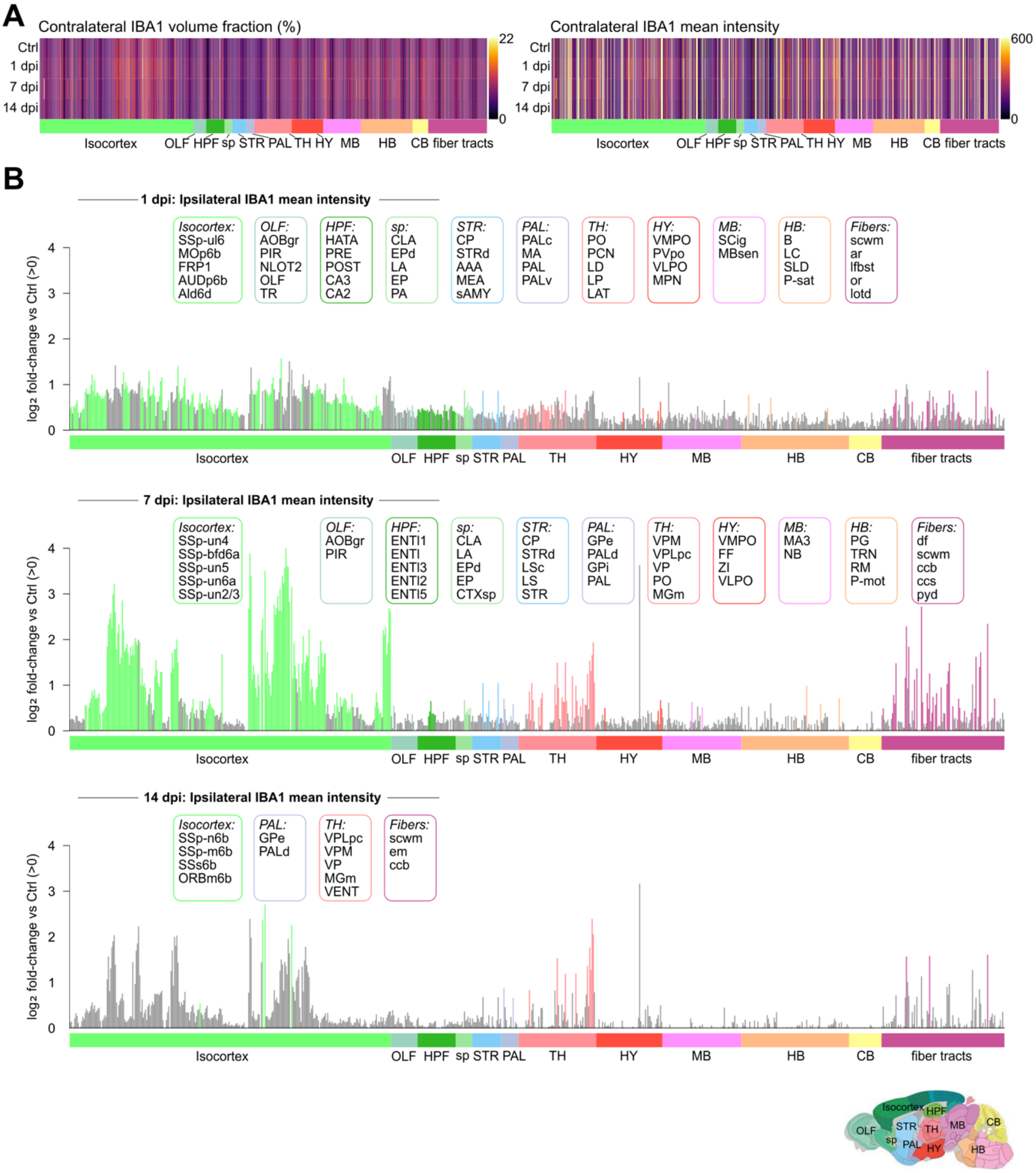


**Additional file 1. Contralateral IBA1 heatmaps and ipsilateral IBA1 intensity changes at three post-stroke timepoints.** (**A**) Heatmaps of contralateral IBA1 volume fraction (%, left) and mean intensity (arbitrary units, right) in control mice and at 1, 7 and 14 dpi. Columns represent individual brain regions ordered by metaregion. (**B**) Manhattan-style plots of the change in ipsilateral IBA1 mean intensity relative to control at 1, 7 and 14 dpi, expressed as log2 fold change (only increases are shown). Regions with significant changes (FDR-corrected

$p \leq 0.05$) are shown in metaregion colours and non-significant regions in grey; boxes list the regions with the largest significant increases within each metaregion. Regions within the infarct core were excluded. Abbreviations: CB, cerebellum; HB, hindbrain; HPF, hippocampal formation; HY, hypothalamus; MB, midbrain; OLF, olfactory areas; PAL, pallidum; sp, cortical subplate; STR, striatum; TH, thalamus; Ctrl, control; dpi, days post-infarction. Other brain region abbreviations follow the Allen Mouse Brain Atlas nomenclature.

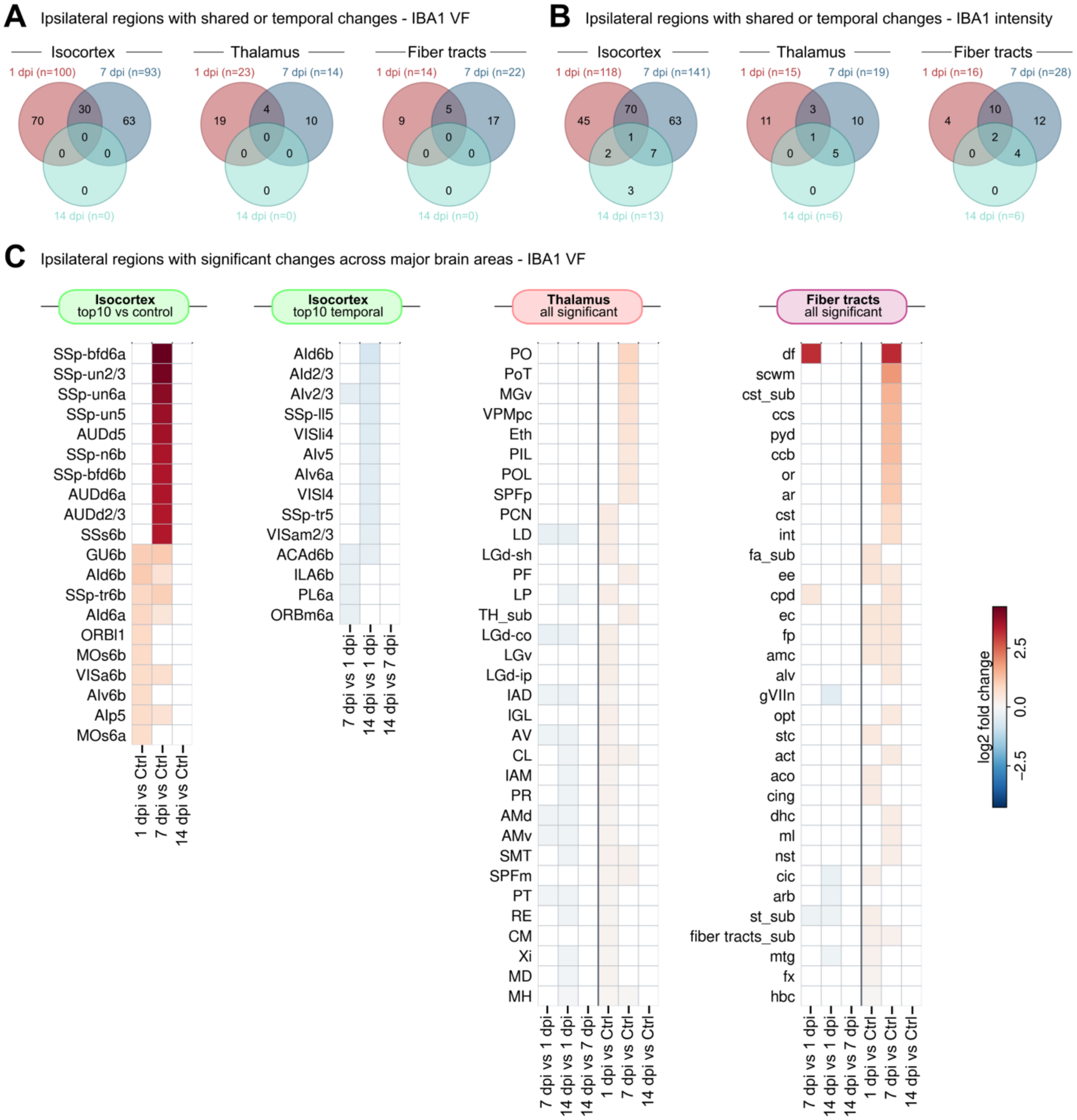

**Additional file 2. Overlap and direction of region-wise IBA1 changes within major brain divisions. (A, B)** Venn diagrams of ipsilateral isocortical, thalamic and fiber tract regions with significant increases relative to control at 1, 7 and 14 dpi for IBA1 volume fraction **(A)** and mean intensity **(B)**. **(C)** Matrix plots of significant changes in ipsilateral IBA1 volume fraction for the ten isocortical regions for each group comparison with the largest changes relative to control, the ten isocortical regions for each group comparison with the largest temporal changes, and all significant thalamic and fiber tract regions. Rows represent brain regions and columns represent group comparisons. Coloured squares indicate significant differences (FDR-corrected $p \leq 0.05$), with colour intensity showing the log2 fold change; red indicates higher and blue lower values in the first group of the comparison (e.g., 7 dpi in "7 dpi vs 1 dpi"); white indicates no significant difference. Abbreviations: Ctrl, control; dpi, days post-infarction; VF, volume fraction. Other brain region abbreviations follow the Allen Mouse Brain Atlas nomenclature.

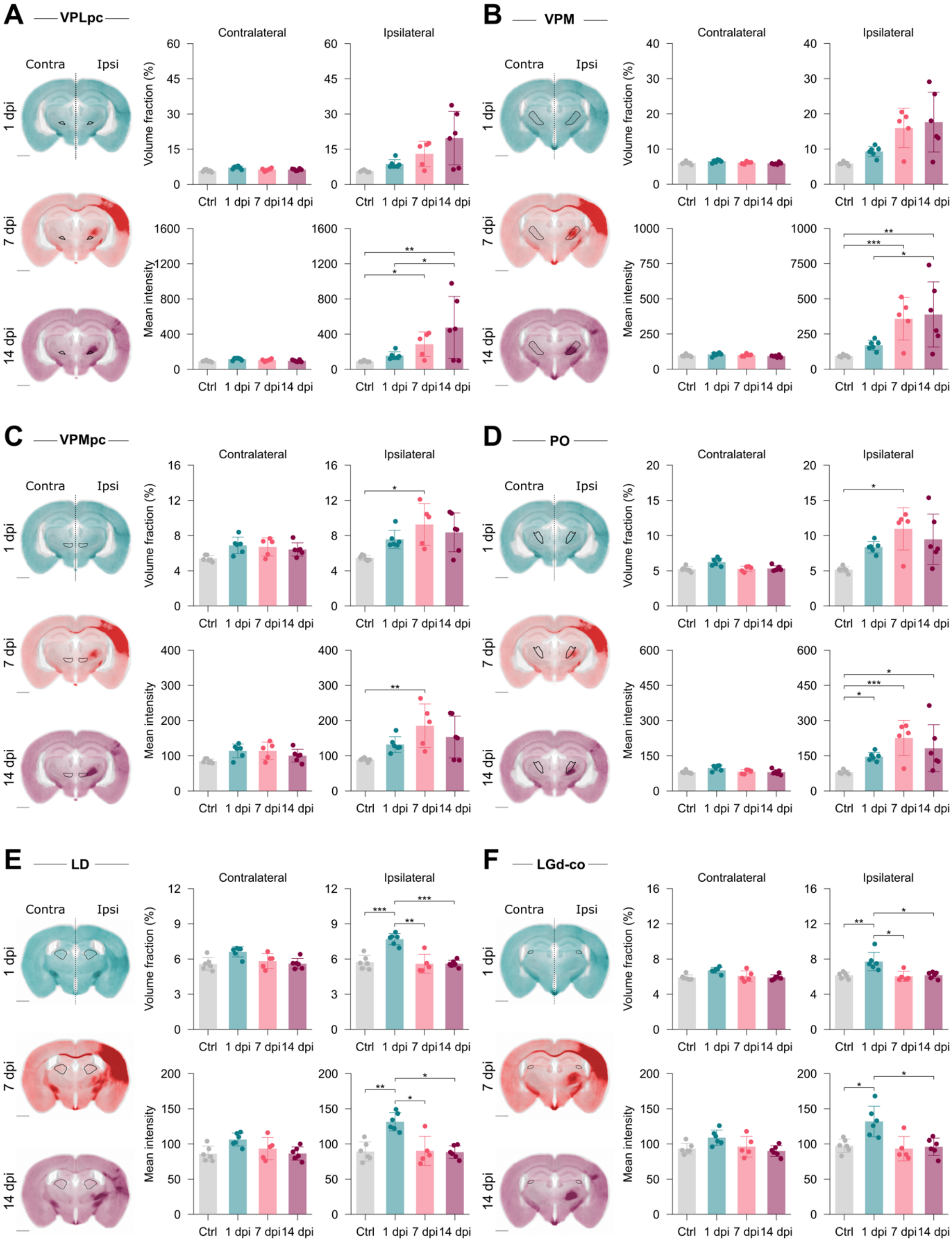



**Additional file 3. IBA1 responses in selected thalamic regions at three post-stroke timepoints.** IBA1 volume fraction and mean intensity in the VPLpc **(A)**, VPM **(B)**, VPMpc **(C)**, PO **(D)**, LD **(E)**, and LGd-co **(F)**. For each region, representative coronal sections of group-average IBA1 volume fraction maps are shown at 1, 7 and 14 dpi with the region outlined. Bar plots show contralateral and ipsilateral volume fraction and mean intensity. Scale bars, 1000 µm. Data are presented as mean ± SEM, and dots represent individual animals. Comparisons are indicated in the bar charts; p-values were corrected using FDR: $p \leq 0.05$ (*), $p \leq 0.01$ (**), $p \leq 0.001$ (***). Abbreviations: Contra, contralateral; Ctrl, control; dpi, days post-infarction; Ipsi, ipsilateral; LD, lateral dorsal nucleus of the thalamus; LGd-co, dorsal part of the lateral geniculate complex, core; PO, posterior complex of the thalamus; VF, volume fraction; VPLpc, ventral posterolateral nucleus of the thalamus, parvicellular part; VPM, ventral posteromedial nucleus of the thalamus; VPMpc, ventral posteromedial nucleus of the thalamus, parvicellular part.

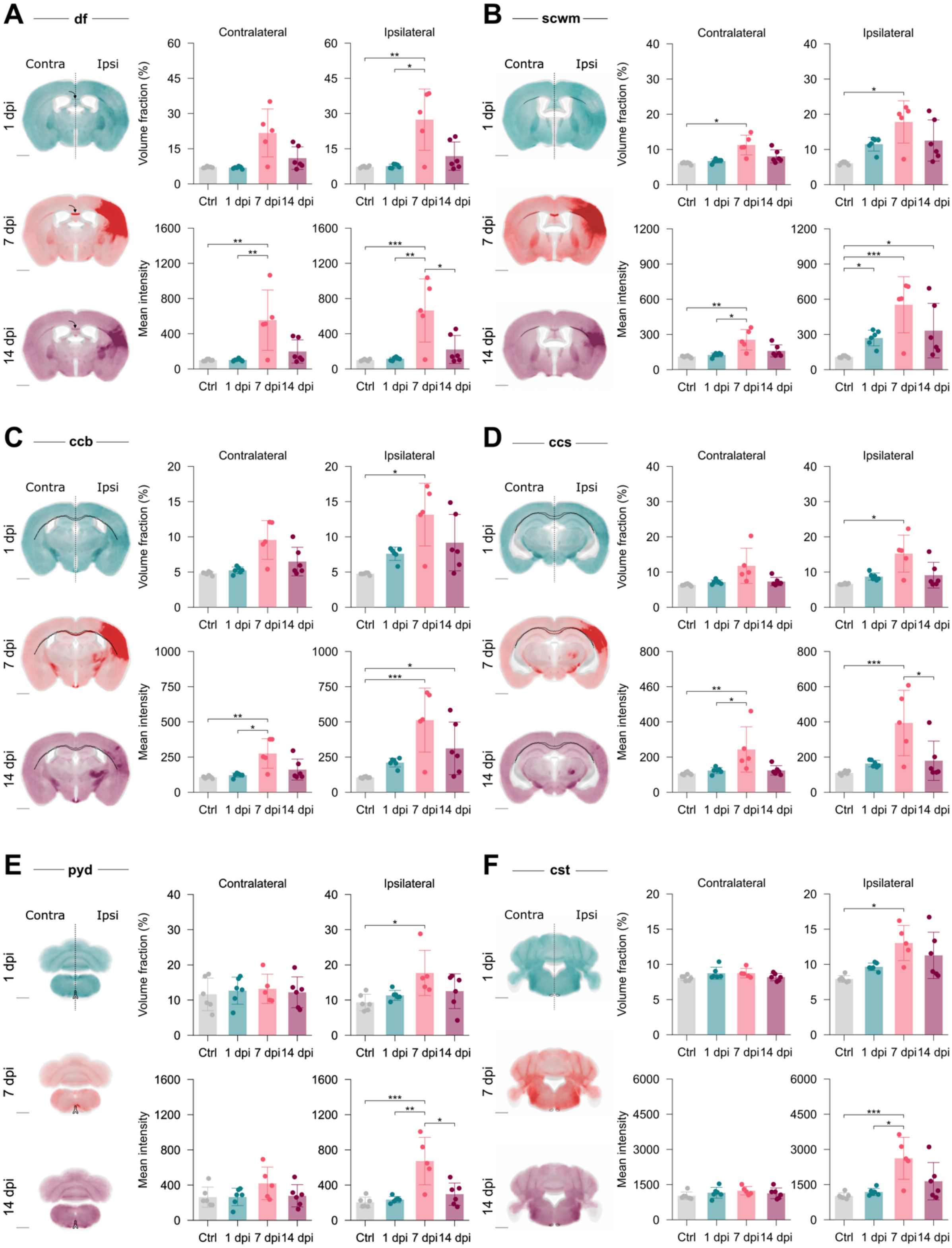


**Additional file 4. IBA1 responses in selected fiber tract regions at three post-stroke timepoints.** IBA1 volume fraction and mean intensity in the df **(A)**, scwm **(B)**, ccb **(C)**, ccs **(D)**, pyd **(E)**, and cst **(F)**. For each region, representative coronal sections of group-average

IBA1 volume fraction maps are shown at 1, 7 and 14 dpi with the region outlined. Bar plots show contralateral and ipsilateral volume fraction and mean intensity. Scale bars, 1000 µm. Data are presented as mean ± SEM, and dots represent individual animals. Comparisons are indicated in the bar charts; p-values were corrected using the false discovery rate (FDR): $p \leq 0.05$ (*), $p \leq 0.01$ (**), $p \leq 0.001$ (***). Abbreviations: ccb, corpus callosum, body; ccs, corpus callosum, splenium; Contra, contralateral; cst, corticospinal tract; Ctrl, control; dpi, days post-infarction; df, dorsal fornix; Ipsi, ipsilateral; pyd, pyramidal decussation; scwm, supra-callosal cerebral white matter; VF, volume fraction.

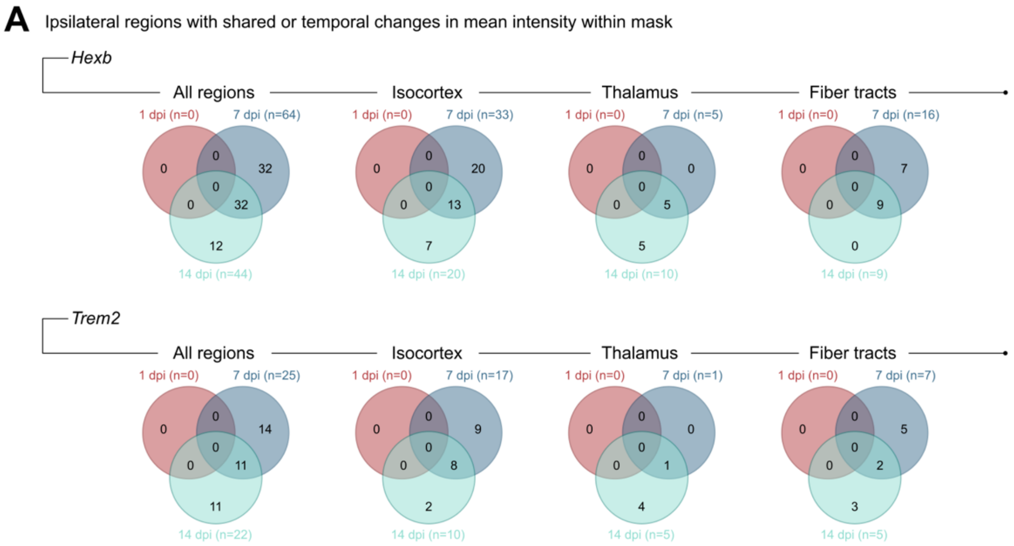



**Additional file 5. Overlap of significant *Hexb* and *Trem2* changes between post-stroke timepoints.** Venn diagrams of ipsilateral brain regions with significant increases in *Hexb* (upper) and *Trem2* (lower) mean intensity relative to control at 1, 7 and 14 dpi, shown for all regions and separately for the isocortex, thalamus and fiber tracts. Significance was defined as FDR-corrected $p \leq 0.05$. Abbreviations: dpi, days post-infarction.

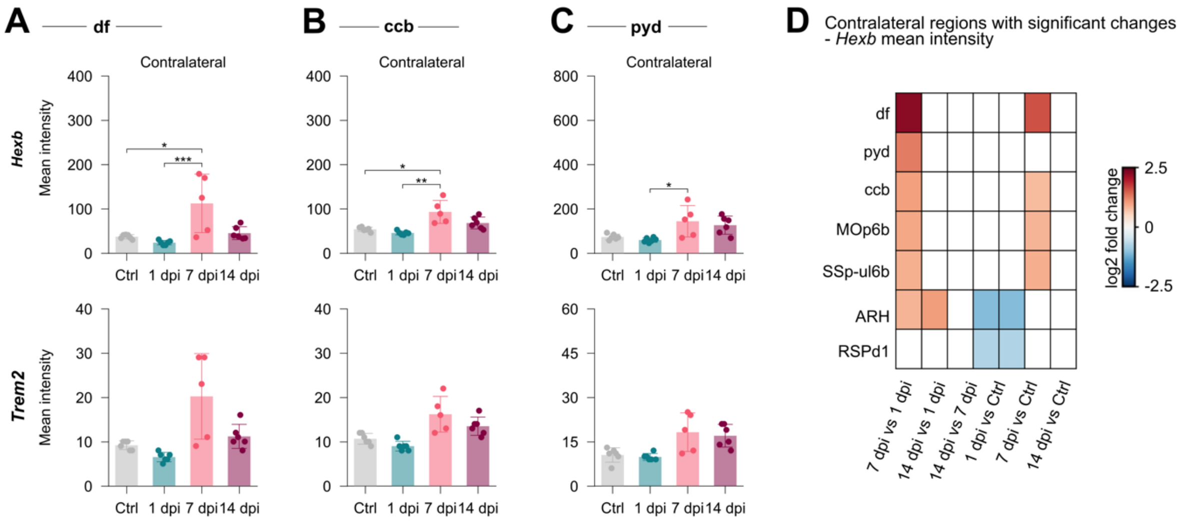


**Additional file 6. *Hexb* and *Trem2* responses in df, ccb, and pyd at three post-stroke timepoints.** Contralateral *Hexb* (upper) and *Trem2* (lower) mean intensity in the df **(A)**, ccb **(B)**, and pyd **(C)**. Data are presented as mean ± SEM, and dots represent individual animals. Comparisons are indicated in the bar charts; p-values were corrected using FDR: $p \leq 0.05$ (*), $p \leq 0.01$ (**), $p \leq 0.001$ (***). **(D)** Matrix plots of significant changes in contralateral *Hexb* mean intensity for all regions relative to control and over time. Rows represent brain regions and columns represent group comparisons. Coloured squares indicate significant differences (FDR-corrected $p \leq 0.05$), with colour intensity showing the log2 fold change; red indicates higher and blue lower values in the first group of the comparison (e.g., 7 dpi in "7 dpi vs 1 dpi"); white indicates no significant difference. Regions within the infarct core were excluded. Abbreviations: ARH, arcuate hypothalamic nucleus; ccb, corpus callosum, body; Ctrl, control; df, dorsal fornix; dpi, days post-infarction; MOp6b, primary motor area, layer 6b; pyd, pyramidal decussation; RSPd1, retrosplenial area, dorsal part, layer 1; SSp-ul6b, primary somatosensory area, upper limb, layer 6b
